# Hierarchical trait filtering shapes bacterial communities across different strata of the oak phyllosphere

**DOI:** 10.64898/2026.12.02.769372

**Authors:** Annabell Rosemarie Wagner, Lucy Saueressig, Anke Becker, Jörg Bendix, Nina Farwig, Nizom Farmonov, Fanhao Kong, Alexander Lach, Christian Lampei, Eric Martiné, Lars Opgenoorth, Stefan Pinkert, Anjaharinony A. N. A. Rakotomalala, Tobias Trauden, Fiona Ullmann, Susanne Walden, Hamed Azarbad, Alexander Goesmann, Stefan Janssen, Robert R. Junker

**Author notes:** Corresponding author: Marburg University, Department of Biology, Evolutionary Ecology of Plants, Karl-von-Frisch-Str. 8, Marburg 35043, Germany.

## Abstract

Trait-based approaches provide a mechanistic framework for understanding how environmental conditions shape community composition. In plant and animal communities, such environmental filtering has been shown to reduce the variance of specific morphological and physiological traits by favoring trait expression suited to local environmental conditions. Whether these filters also act on bacterial traits that describe their ecological amplitude, genomic features, cell phenotype, and cell shape remains understudied. Here, we applied a trait-based approach to leaf epiphytic bacterial communities associated with *Quercus robur* and investigated whether bacteria colonizing this habitat are characterized by specific and non-random traits. More specifically, in a hierarchical approach, we first compared the trait distribution of bacteria colonizing the phyllosphere of the pedunculate oak (*Quercus robur*) to a global trait pool, and second whether the micro-climatic gradient within individual tree crowns across four seasons further selects for specific traits. Considering variable occurrences among bacterial taxa as a proxy for adaptation to the phyllospheric lifestyle, the bacterial communities were classified into persistent, dynamic, and transient components based on spatial and temporal occurrence. However, the magnitude incompleteness of current bacterial trait databases remains a major limitation for such analyses, restricting both the number of taxa and the range of traits that can be considered. Our analysis confirmed a hierarchical filtering: first the oak phyllosphere, as a macrohabitat, filtered bacterial taxa based on their traits more strongly than expected under random community assembly expectations, second the within-tree crown microclimatic heterogeneity (sun and shade leaves) further differentiated trait profiles within this pre-filtered phyllosphere community. Our findings demonstrate that trait based-approaches can resolve hierarchical environmental filtering across spatial and temporal scales and thereby provide a mechanistic perspective on the assembly of host-associated microbial communities.

## Introduction

Environmental filtering structures bacterial communities across spatial scales, ranging from the level of broadly defined macrohabitats, such as the plant phyllosphere, down to micro-niches at the sub-millimeter scale (Martiny *et al*., 2006; Kim *et al*., 2026). The leaves within different strata of tree crowns experience a remarkable microclimatic heterogeneity, ranging from hot, dry, high-radiation conditions in the top canopy to conditions to cooler, more humid, and lower in radiation in the lower canopy (Leuschner *et al*., 2023). These contrasting conditions induce intra-individual variation in morphological and physiological leaf traits leading to the distinct phenotypes of sun– and shade-leaves (Durand *et al*., 2022), which has been shown to translate into differences in bacterial community composition and diversity (Herrmann *et al*., 2021). Leaf-traits differentiation further changes with seasonal shifts in weather conditions, leaf development and senescence (Howe *et al*., 2023).

In plant– and animal-sciences, trait-based ecology provides a mechanistic understanding for community assembly and enables generalizations observable across ecosystems independent of species’ identity (HilleRisLambers *et al*., 2012; Díaz *et al*., 2016; de Bello *et al*., 2021; Junker *et al*., 2023). While bacterial taxonomic composition has been shown to indicate specific habitats better than gene-level functional composition (Kim *et al*., 2026), higher level physiological and morphological, metabolic, genomic and niche-related traits may help to understand differences in bacterial community across different (micro-) habitats (Laderriere *et al*., 2026). Such trait based approaches for bacteria remain rare, but recent analyses suggest that bacterial communities can also be positioned within a multidimensional trait space revealing generalizable ecological strategies (Martiny *et al*., 2013; Hoffert *et al*., 2026). One example is the Y-A-S framework proposed by Malik et al. (2020), which positions bacteria along the axes yield (Y), resource acquisition (A), and stress tolerance (S) similar to Grime’s CSR strategies in plants (Grime, 1974, 1977).

Genomic traits (genome size, GC content, rRNA operon copy number), and phenotypic traits (motility, gram type, sporulation ability) and abiotic tolerances have been proposed as proxies for bacterial ecological strategies, reflecting trade-off between dispersal, stress tolerance, and resource acquisition (Krause *et al*., 2014; Barberán *et al*., 2017; Ramond *et al*., 2025; Hoffert *et al*., 2026). However, information on such traits remains limited, and existing trait databases (Madin *et al*., 2020) are still in the early stages of systematic standardization (Ramond *et al*., 2025; Hoffert *et al*., 2026). Cébron *et al*. (2021) introduced one of the first bacterial trait databases reflecting ecological strategies of bacteria. The latest version of BactoTraits (Laderriere *et al*., 2026) provides a comprehensive collections of bacterial traits, derived from existing databases. It is important to highlight that BactoTraits contains measured morphological and physiological traits on strain level, rather than predicted functional profiles based on 16S rRNA as marker genes using tools such as PICRUSt2 (Douglas *et al*., 2020). In tree crowns trait-based approaches may reveal whether the phyllosphere filters for a non-random set of bacterial traits and whether canopy position and seasonal shifts represent further filters on the trait-level. Rather than asking whether the composition of bacterial taxa is specific to the tree phyllosphere and additionally differs with canopy position and seasonality, we can ask which life-history strategies are selected by the phyllospheric habitat and contrasting micro-niches within a single tree (Kembel *et al*., 2014). Studying empirical data on bacterial communities with trait-based analyses is a key step toward identifying ecological strategies of bacterial communities and linking them to environmental dynamics. These patterns can help generate hypotheses about the mechanisms shaping bacterial communities in relation to habitat and host conditions.

Microbial taxa on tree leaves may be host-specific and largely unresponsive to exogenous factors, remaining persistent community members, or filtered by abiotic conditions, dynamically colonizing leaves at specific canopy positions or seasons (Redford *et al*., 2010; Nemergut *et al*., 2013). Such patterns are often discussed in the context of the core microbiome defined as permanent and functionally important members of the phyllosphere (Grady *et al*., 2019). However, temporal persistence does not necessarily imply functional importance, but rather reflects the stability of occurrence under varying environmental conditions (Shade & Handelsman, 2012). In contrast, dynamic taxa, are more sensitive to changes in resource availability, climatic conditions, or host status (Nemergut *et al*., 2013; Shade *et al*., 2014).

By linking trait patterns to persistent, dynamic and transient bacterial community components, we shift the focus from pattern to process, connecting canopy microclimate and seasonal change to the functional responses of bacterial communities. In this study, we apply a trait-based approach to assess whether the oak leaf microbiome is a result of a hierarchical environmental filter: a macrohabitat filter that first selects taxa with specific and non-random traits and a microhabitat filter that further shapes the trait composition based on canopy position and seasonal environmental variation. Using 16S rRNA amplicon sequencing and phenotypic traits from the BactoTraits, we characterize trait distributions on a spatial and temporal scale.

We hypothesize that

1. The oak phyllosphere filters acts as a macrohabitat filter, resulting in bacterial trait profiles that differ from those expected under random community assembly from a global set of bacteria.
2. Canopy position and seasonality represent a second filter that leads to spatial and temporal trait-divergences, with sun-exposed and shaded canopy position favoring different ecological strategies in response to the environmental heterogeneity within the tree canopy
3. Persistent taxa are expected to show weaker spatial and temporal responses, whereas dynamic and transient taxa are expected to respond more strongly to variation in canopy position and seasonality.

## Materials and Methods

### Study site

In May 2023 we selected and labelled eight tree individuals of *Quercus robur* in the “Marburg Open Forest” (50° 50’ 27.69” N, 8° 41’ 3.82” E), a 1.5 km² mixed temperate forest in Hesse, Germany (Friess *et al*., 2019). We defined two canopy positions based on height, cardinal direction, and distance from the trunk. From each tree, six branches were selected and labeled (three per canopy position): Three fully exposed to sunlight (upper position, south-facing, in the periphery) and three shaded (lower position, north-facing, near the trunk). These positions capture vertical and horizontal gradients in light exposure (sun-exposed versus shaded), temperature and humidity. Branches were accessed by using single rope tree climbing technique.

### Sampling of bacterial communities

We sampled four times during the growing seasons of 2023 and 2024 (June, July, August, and September) from eight individual *Q. robur* trees. Sampling was performed between 8:30 AM and 2:00 PM in dry weather conditions. From each tree, two leaves were collected from each branch (*n* = 2), each leaf was treated as one individual sample, thus we collected a total of *n* = 2 leaves * 6 branches * 8 trees * 2 years = 768 leaf samples. Leaves were placed into sterile Petri dishes (Greiner Bio-One, Kremsmünster, Austria) using gloves and disinfected forceps. Samples were stored and transported in a cooling box at 4°C for further processing.

### Bacterial community and DNA extraction

For microbial community collection each sample was transferred in a sterile bag (9 cm x 25 cm) containing 20 ml phosphate-buffered saline (RotiFair PBS 7.4, Carl Roth, Karlsruhe, Germany). A Pulsifier II PUL200 (Microgen Bioproducts Ltd, Surrey, UK) was used to detach bacteria from the leaf surface into buffer using high frequency vibration (3 x 30 seconds). The suspension was transferred into 50 ml falcon tube and centrifuged (7000 x g, 20 min, 4°C). Pellets were resuspended in 2 ml of their supernatant and mixed by vortexing. 1 ml of concentrated suspension was transferred in a 1.5 ml Eppendorf tube, shock-frozen in liquid nitrogen to preserve community composition, and stored at –80 °C until DNA extraction. For 16S amplicon sequencing, one sample per branch was randomly selected for 2023 (*n* = 178 samples), whereas all 384 samples were processed for 2024. DNA was extracted using DNeasy Plant Pro Kit (Qiagen, Hilden, Germany). 1 ml of each suspension was transferred to a disruption tube with 500 µl of lysis solution and a single metal bead, then homogenized in a mixermill (MM200, Retsch, Haan, Germany) at 30 Hz for 10 min. Further DNA extraction steps followed the manufacturer´s protocol (‘DNeasy® Plant Pro Kit Handbook’, 2019).

### DNA sequencing and bioinformatics

To identify bacterial community the hypervariable V5-V6 regions of the 16S rRNA gene were sequenced using paired-end Illumina MiSeq technology by LGC Genomics (Berlin, Germany). Primers 799F (AAC MGG ATT AGA TAC CCK G) and 1115R (AGG GTT GCG CTC GTT G) were used to minimize chloroplast and cyanobacterial sequence amplification (Anguita-Maeso *et al*., 2022). Bioinformatics were performed with QIIME 2 version 2024 (Bolyen *et al*., 2019). Sequencing adapters and primers were clipped by LGC Genomics using bcl2fastq2 v2.20 (Illumina Inc., 2017). Forward reads were trimmed to 150 bp and sequence data was denoised with DADA2 via the qiime dada2 denoise-single workflow (Callahan *et al*., 2016). Taxonomy was assigned to Amplicon Sequence Variants (ASVs) using the q2-feature-classifier (classify-sklearn) naive Bayes classifier (Pedregosa *et al*., 2011; Bokulich *et al*., 2018) and Silva 138.2 reference database (Quast *et al*., 2012). To remove PCR amplification artifacts and contamination, we retained only ASVs that appeared in a minimum of two samples. Non-target sequences were removed by excluding ASVs assigned to Archaea and unclassified (domain level), Cyanobacteria and Chloroflexota (phylum level), chloroplast-derived lineages and Rickettsiales (order level). This process resulted in 3,758 bacterial ASVs. To determine minimum sequencing depth for sample inclusion, we performed a rarefaction analysis with the Rarefaction Tool Kit “rtk” 0.2.6.1 (Saary *et al*., 2017) and vegan (Oksanen *et al*., 2001). Curves were generated for each sample by subsampling at intervals of 500 reads. For each curve, we calculated the number of reads at which 90% of ASVs were detected, and used the median to establish a minimum sequencing depth threshold. Samples below this threshold were excluded, resulting in *n* = 520 samples with a mean read number per sample of 88,684 reads.

### Definition of community subset

The complete bacterial community was separated into persistent, dynamic and transient subsets based on temporal and spatial occurrence patterns across four sampling months and two canopy positions. A sensitivity analysis testing thresholds from 0% to 100% (steps of 1%) was performed to select a suitable occurrence threshold (Figure S1). A threshold of 10% was selected balancing community coverage and temporal persistence. Persistent ASVs were defined as those present in ≥10% of samples in all four months in at least one canopy position (sun-exposed, shaded, or both). Dynamic ASVs were present in ≥10% of samples in at least one month, excluding persistent ASVs. Transient ASVs did not meet any of the criterion for persistent nor dynamic. Resulting in four bacterial community datasets: complete bacterial community (520 samples, 3,758 ASVs, 466 genera); persistent (520 samples, 229 ASVs, 55 genera); dynamic (513 samples, 366 ASVs, 87 genera) and transient subset (510 samples, 3,163 ASVs, 441 genera) (Figure S2). Persistent, dynamic, and transient subsets accounted for 77.19%, 16.06%, and 6.75% of total reads respectively (Table S10). CSS (cumulative sum scaling) normalization was applied to account for differences in sequencing depth across samples (Paulson *et al*., 2013).

### Obtaining trait data and imputation of missing values

Phenotypic and physiological trait data were obtained from BactoTraits (Laderriere *et al*., 2026), comprising 31 empirically measured traits covering up to 21,747 bacterial strains, 3,671 genera and 645 families, derived from BacDive (Schober *et al*., 2025), rrnDB (Stoddard *et al*., 2015), and genomesizeR (Mercier *et al*., 2024). Variables cover physiological, morphological, metabolic, and genomic traits from strains derived from various habitats e.g. soil, phyllosphere, mammals or marine environments (Stoddard *et al*., 2015; Sayers *et al*., 2025; Leibniz Institute DSMZ, 2026). Taxonomic assignment follows SILVA 138.2, enabling genus-level trait inference from 16S rRNA amplicon data. Due to incomplete trait coverage in BactoTraits, missing values (59% on average across traits) were imputed at species level using a random forest-based approach (missRanger; (Mayer, 2017)). Imputation procedures and validation analyses are described in Method S1 (Tables S1–S5).

### Trait selection and community weighted means

We aimed to select traits sufficiently conserved at genus level, as phylogenetic conservatism varies among microbial traits (Martiny *et al*., 2013; Goberna & Verdú, 2016). We therefore quantified within-genus trait variation and calculated a reliability index combining genus-level data coverage and the reduction in within-genus trait variation relative to the global variation (Methods S2). Traits were retained if the reliability index R > 3 and the MAD reduction index > 0.3.

The 15 selected traits covered four groups: *ecological amplitude: temperature tolerance, and NaCl tolerance; genomics: genome size, GC Content, and* 16S rRNA copy number*; cell phenotype: gram-negative, gram-positive, spore formation, motility, and multicellularity; and cell shape: coccus-, rod-, filament-, curved-, and spiral-shaped* (Table S6).

To receive trait profiles on the community-level, community-weighted means (CWMs) per trait were calculated (Garnier *et al*., 2004; Lavorel *et al*., 2008). Each of the four genus-level datasets (complete bacterial community, persistent, dynamic and transient subset) were filtered to keep only genera with trait information in the BactoTraits. This resulted in 425, 50, 75 and 402 genera for the complete, persistent, dynamic, and transient datasets, respectively. Taxonomical coverage and composition were assessed for community datasets before and after restriction on taxa represented in the trait database (Method S3).

For each of the four trait datasets CWM was calculated for all 15 functional traits on genus level as the abundance-weighted means of trait values:

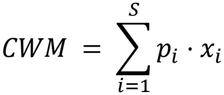

where *p_i_* is the relative abundance, *x_i_* is the trait value of genus *i*, and *S* the number of genera in each trait dataset. Binary traits were coded as 0 or 1 per genus. Their CWM therefore corresponds to the abundance-weighted proportion of the community expressing the trait.

### Statistics

#### Macrohabitat filter: null model analysis

To test whether the oak leaf as macrohabitat filters for taxa possessing specific traits, we compared the observed community weighted means (CWMs) of the 15 selected traits (*n* = 520 communities) to CWMs generated under null-model assumptions. To isolate the signature of environmental trait filtering, the null model generated 999 randomized communities for each observed community. The observed richness and abundance distributions (CSS-normalized read counts) were held constant, while associations between taxa and traits were broken by randomly sampling genus identities without replacement from the BactoTraits database (Laderriere *et al*., 2026). Null CWM values were calculated for 999 randomized iterations across 520 communities (520 x 999), generating a global baseline distribution of 519,480 null CWM values per trait. To assess distributional differences, we pooled the 999 randomized iterations into a global null distribution and calculated the Kolmogorov–Smirnov (K–S) statistic (D_observed_) between observed CWMs and this distribution. 1) A null distribution of K–S statistics (D_null_) was done by comparing each randomized iteration separately against the pooled null distribution. 2) To test directional shifts in mean CWMs, we performed a permutation test. We calculated mean CWMs for the observed communities and each of the 999 null iterations, and the global null mean from the pooled distribution. We then calculated absolute deviations of the observed and individual null-iteration means from this global mean. 3) Effect sizes were quantified using Cohen’s d, calculated as the difference between observed and global null means divided by the mean standard deviation across the 999 null iterations.

#### Microhabitat filter: linear mixed effect models

To test whether trait profiles differed between microhabitats across four trait datasets (complete bacterial community, persistent, dynamic, and transient subsets), we applied linear mixed-effects models separately for each of the 15 traits and four datasets, including canopy position, month, their interaction, and year as fixed effects and tree identity as a random intercept. Results were visualized as heatmaps of model-based estimated marginal means (EMMs) per canopy position and month, adjusted for the other model terms and rank-coded within each trait. Non-significant main effects were represented by the grand mean of the groups. Significant, but not ecologically interpretable results due to too small differences in group mean value were excluded from interpretation.

### Community composition analysis

To test whether taxonomic responses to the microhabitat filter differed among the complete bacterial community and persistent, dynamic, and transient taxa, we analyzed community composition separately using dbRDA on Bray–Curtis distances of CSS-normalized read counts. Model significance was assessed using permutational ANOVA (anova.cca), while marginal effects were evaluated using PERMANOVA (9,999 permutations each). Separate dbRDA models were fitted per factor with remaining factors as conditioning variables. To test whether canopy-position effects varied across months we added canopy position × month interaction term to the dbRDA model, conditioning on tree identity and sampling year and fitted month-specific dbRDA models to resolve the interaction. Tree-blocked bootstrapping (9,999 iterations) was used to estimate monthly partial R² and 95% confidence intervals for each subset (Field & Welsh, 2007). To compare canopy position and month effects, three partial dbRDA models were fitted to receive marginal R². The difference *ΔR*² = *R*²*month* − *R*²*exposition* was calculated per iteration, and robustness was assessed by whether the 95% CI excluded zero. Additionally, spatial and temporal variation in alpha diversity was assessed using linear mixed-effects models for the complete bacterial community (Figure S3).

## Results

### Trait-filtering at the macrohabitat level

To test whether the oak leaf phyllosphere filters for specific bacterial traits as a macrohabitat filter, we compared the observed community-weighted means of all 15 traits, covering ecological amplitude, genomics, cell phenotype, and cell shape, against null models (Figure 1). Bacterial communities observed showed clear trait shifts across all 15 traits. The observed distribution of CWMs as well as their means significantly deviated from null model expectations. Genomic traits were filtered for bacteria with higher GC content, larger genome sizes, but fewer 16S rRNA copy numbers. Phyllospheric bacterial communities also differed in physiological and lifestyle traits from null models. They have a lower temperature optimum and salinity tolerance, a lower prevalence of sporulation taxa, but a higher prevalence of motility taxa. Furthermore, the oak leaf phyllosphere was dominated by Gram-negative and rod-shaped bacteria, with a higher prevalence of multicellularity.

**Figure 1.**
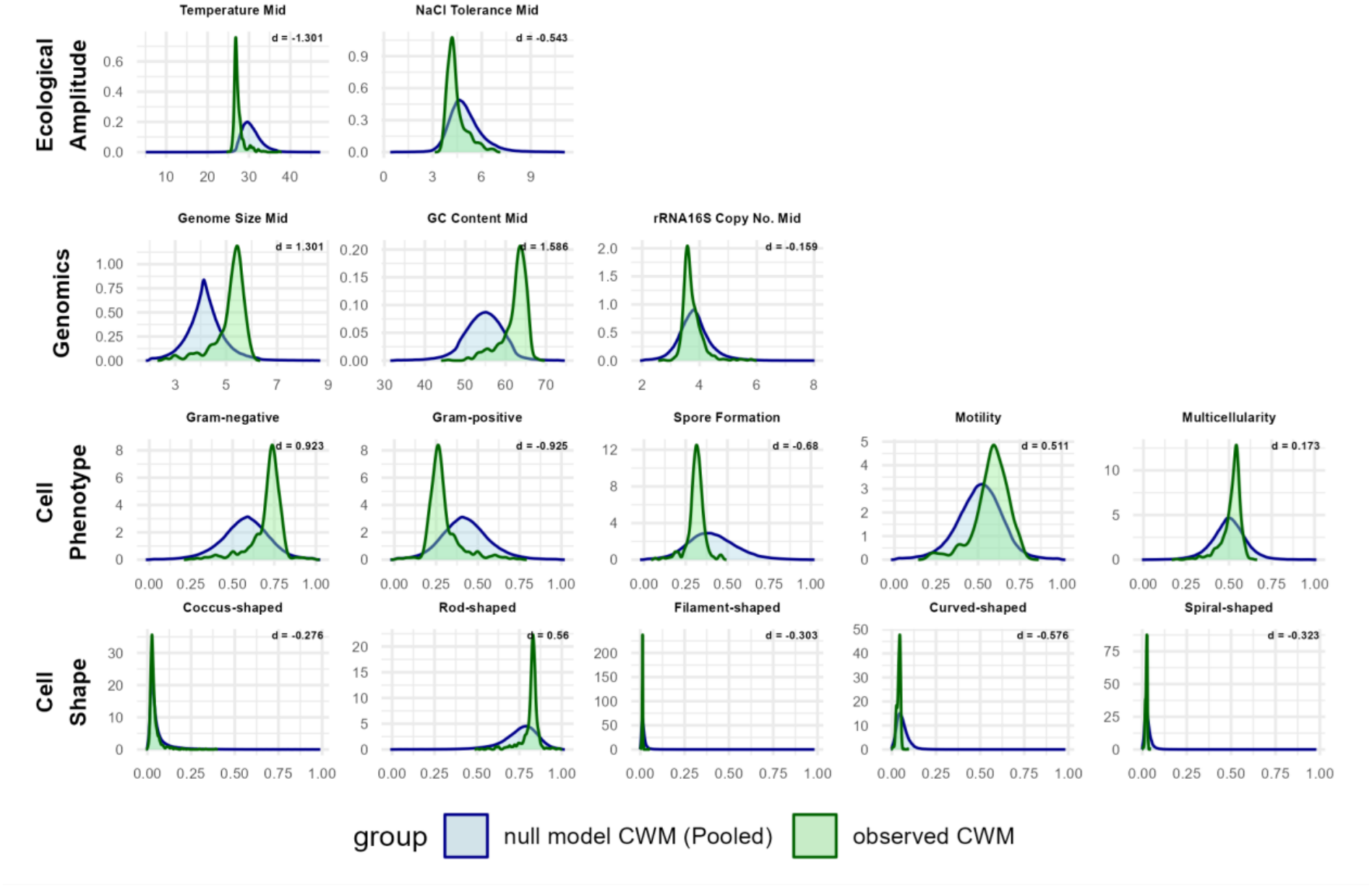
Observed versus null-model community-weighted trait means (CWM) for the complete phyllosphere community, grouped by trait category (Ecological Amplitude, Genomics, Cell Phenotype, Cell Shape). For each of the 15 traits, the null distribution (blue) was calculated by randomly drawing genera from the total BactoTraits database pool with replacement of community identity, matching each observed community in sample size, and recalculating the CWM over 999 permutations. The observed CWM distribution (green) is shown. Cohen’s d indicates the standardized effect size between the observed mean and the pooled null distribution.

### Trait differentiation at the microhabitat level

To test whether bacterial trait profiles differ between microhabitat at an intra-individual level in the tree crown, we analyzed the effects of canopy position, month, and their interaction based on community-weighted means of all 15 traits applying linear mixed-effects models (Figure 2). Bacterial traits were consistently differentiated by canopy position and month across the complete bacterial community (Figure 2). Sun-exposed communities were dominated by bacteria with smaller genomes, lower GC content and higher temperature optimum. In contrast, shaded communities consisted of bacteria with higher genome size and GC content. The greatest differences among canopy positions were observed for genomic traits and traits related to ecological amplitude, especially genome size, GC content, and temperature tolerance. In addition to this spatial differentiation, trait profiles shifted over the growing season for 13 of 15 traits. These seasonal shifts were most pronounced in the same trait groups that differed between canopy positions, particularly temperature, genome size and GC content and also motility. The differentiation between microhabitats was season-dependent. Interactions between canopy position and month were observed for 13 of the 15 traits. (Table S8 – S10)

**Figure 2:**
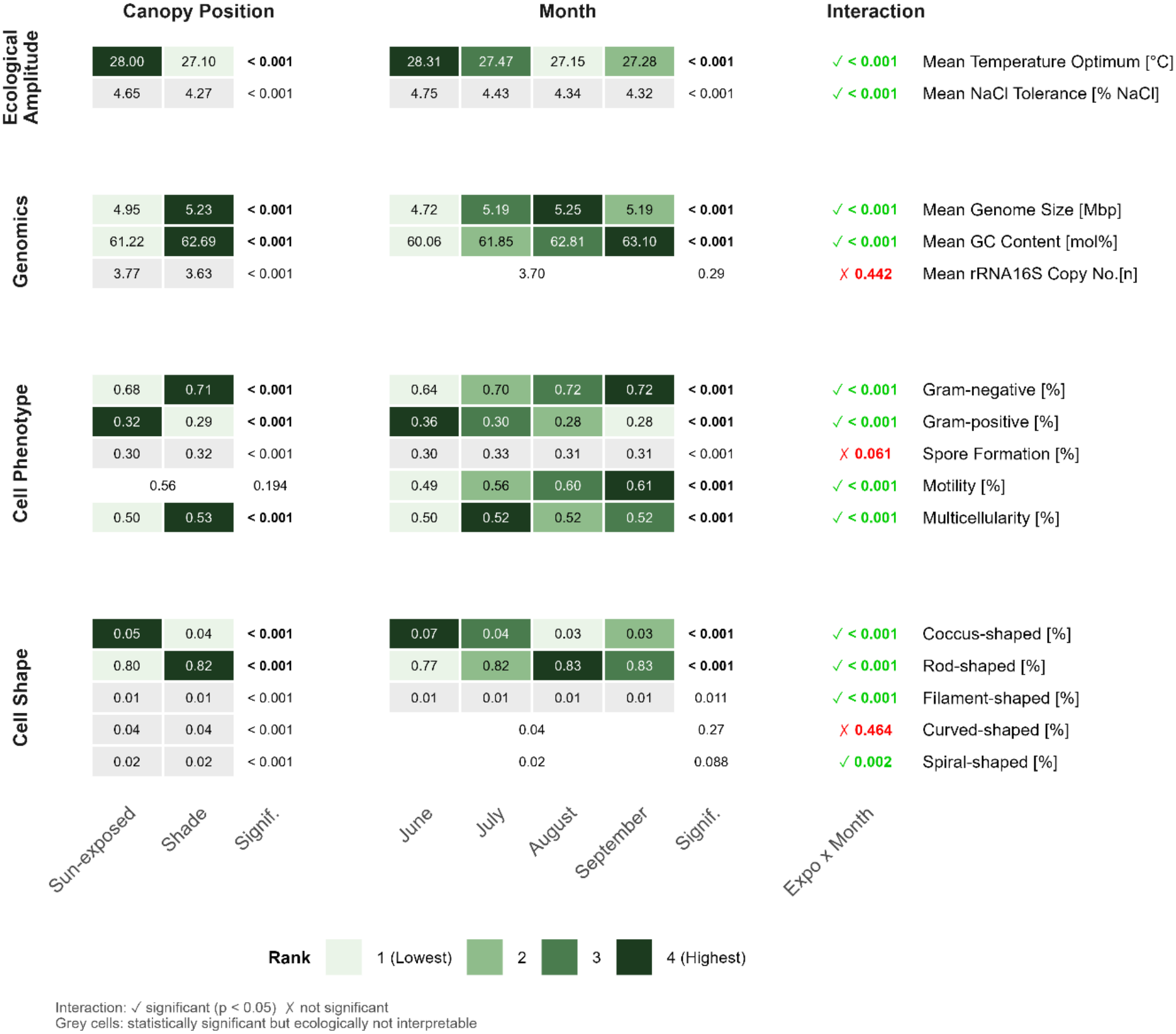
Heatmap showing results of linear mixed effect models for Community weighted mean (CWM) per trait across canopy position and sampling months for complete bacterial community. Values in tiles representing the estimated marginal mean (EMMs) of each group. If there was a significant effect, colors of tiles are ranked from the lowest (rank1 light green) to the highest (rank4, dark green), for canopy position only rank 1 and rank 4 is used. White tiles indicate no significant effect and showing the grand mean of the group. Grey tiles indicate statistical significance, but are considered as no ecological interpretable effect. Effects of interaction for canopy position x sampling month indicated by (✓ significant, ✗ not significant) and p value with α < 0.05. Trait units are shown in brackets in trait-labels. Traits are sorted by category.

### Specific responses of persistent, dynamic, and transient taxa

To test whether persistent, dynamic, and transient taxa respond differently to spatial and temporal variation, we compared their taxonomic composition, trait differentiation, and community composition across canopy positions and months. Pseudomonadota dominated the complete bacterial community (66.5%) followed by Bacteroidota (15.6%) and Actinomycetota (11.3%) (Figure S4 A). Overall phylum composition remained similar across persistent, dynamic and transient taxa compared to the complete bacterial community (Figure S4 E-H). The subset containing the genera with available trait information only retained the overall taxonomic profile across the four restricted community datasets (Table S11). Procrustes analysis confirmed sufficient concordance between the original and subsetted community profiles for the complete bacterial community and persistent, dynamic, and transient taxa supporting suitability for trait-based analyses (Table S12).

Spatial and temporal differentiation of trait profiles and community composition differed among persistent, dynamic, and transient communities (Figure 2, Figure S5-S7). At the trait level, persistent taxa showed a pattern of canopy differentiation similar to that of the complete bacterial community. Dynamic and transient taxa deviated from the overall pattern, with four out of 15 traits showing a different pattern in dynamic taxa and two out of 15 traits in transient taxa (Figures S5–S7, Table S9, S10). Seasonal shifts also differed among persistent, dynamic, and transient taxa, with significant changes across months for most traits in persistent and dynamic taxa and weaker seasonal responses in transient taxa (Figure S5–S7). In contrast, the seasonal modulation of canopy differentiation showed a clear gradient with temporal persistence. Significant canopy position × month interactions occurred for 13 of 15 traits in persistent taxa, seven of 15 traits in dynamic taxa, and none in transient taxa (Figure S5–S7).

At the community composition level, persistent, dynamic, and transient taxa differed consistently between canopy positions, with the strength of spatial structuring decreasing from persistent to transient taxa (dbRDA: canopy position: R² = 4.6%, 1.7%, and 1.5% for persistent, dynamic, and transient taxa, respectively) (Figure 3, Table S13, S14). In contrast, for dynamic taxa, temporal variation explained more variation than canopy position, and this difference was supported by a tree-blocked bootstrap comparison of marginal R² values (ΔR² = R²month − R² canopy position; 95% CI excluding zero), whereas spatial and temporal variation contributed similarly to community differences in persistent taxa and transient taxa (ΔR² 95% CI including zero) (Figure S8, Table S14, S15). Across persistent, dynamic, and transient taxa, spatial differences in community composition changed over the course of the growing season (persistent: R² = 1.1%, dynamic: R² = 1.0%, transient: R² = 0.7%; Table S15, S16).

**Figure 3:**
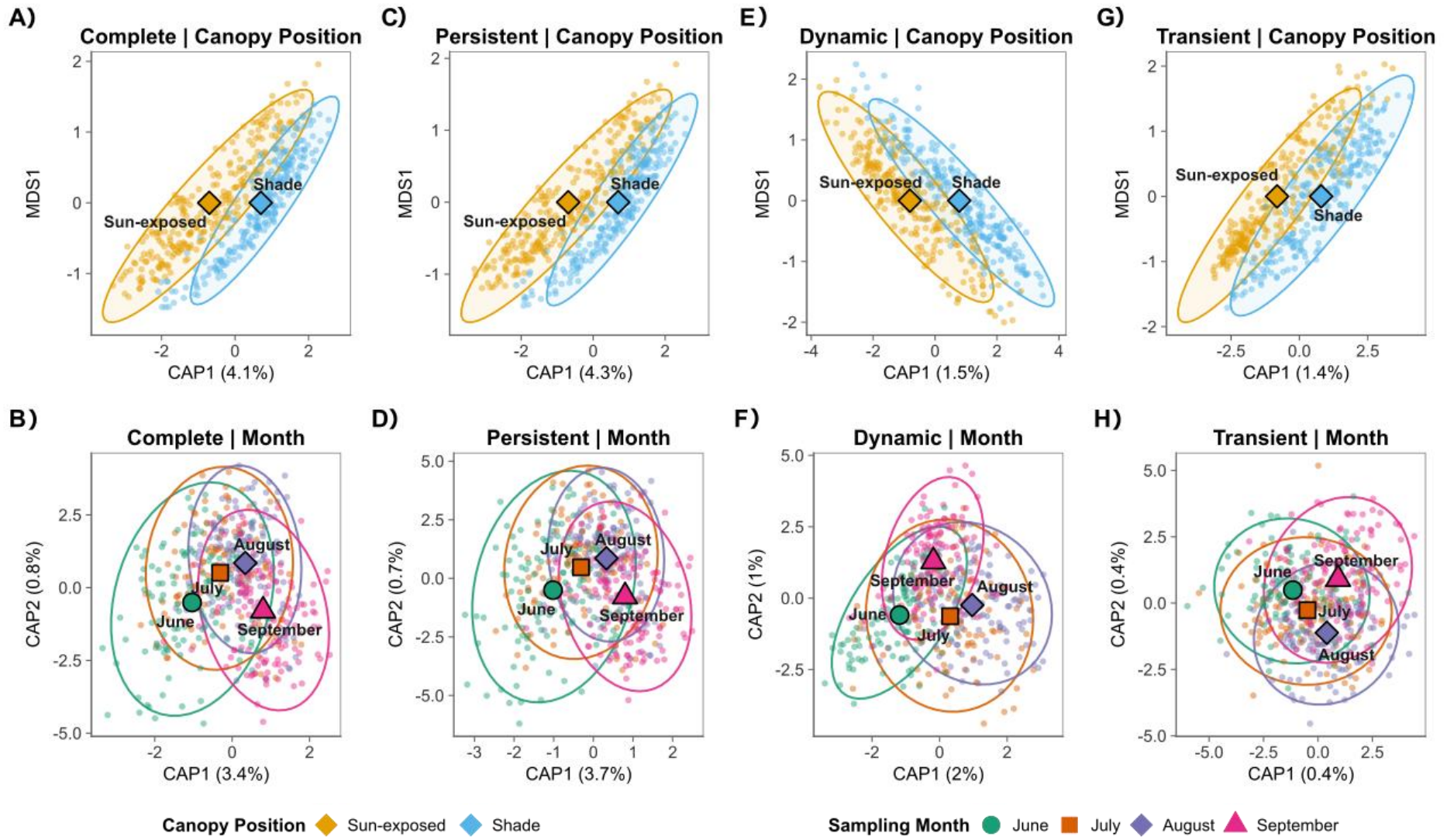
**Partial distance-based redundancy analysis (dbRDA) of phyllosphere bacterial community composition across canopy position and month based on Genus Level**. Models assessed separated the effect of either canopy position or sampling month constrained by sampling year and tree identity to exclude those effect. Panels showing community structure of complete bacterial community A, B and the persistent C, D dynamic E,F and transient G,H subset on epiphytic bacteria on oak leaf surfaces. Model significance was tested using permanova (iteration: 9999). Color reflecting sample group identity and large symbols reflecting the community centroids n per group, Ellipses represent 95 % confidence interval. The percentage of variance explained by CAP1 (canopy position) or CAP1 and CAP2 (month) is shown in parenthesis in each axis label.

## Discussion

Our results verified our hypothesis on the spatial and temporal distribution of temporal taxa and environmental trait filtering. Community weighted means (CWMs) of oak phyllosphere bacteria represented a specific, non-random subset of CWMs compared to null model assumptions. This initial trait filtering was followed by a spatial and temporal filtering within the tree crown with specific CWMs on sun and shade leaves and across the season. Persistent, dynamic, and transient bacterial taxa responded differently to these filters, as reflected in distinct spatial and temporal differentiation of trait profiles and community composition across community subsets.

The strongest evidence for trait filtering occurred at the macrohabitat level, where phyllosphere communities differed distinctly from the global reference trait pool. Shifts in community-weighted mean trait expression were consistent with adaptations to be expected for a phyllospheric lifestyle. Leaf surfaces are nutrient-limited, with spatially heterogenous resources (Mercier & Lindow, 2000). Changing weather conditions also cause unpredictable availability of nutrients and water (Keegstra *et al*., 2022). Leaf-associated bacterial communities featured larger genomes, higher GC content, increased motility, and more Gram-negative taxa, suggesting metabolic versatility, resource opportunism, active resource foraging and a tendency for using labile carbon sources (Kramer & Gleixner, 2008; Bentkowski *et al*., 2015; Fanin *et al*., 2019; Malik *et al*., 2020b; Kim *et al*., 2026). Metabolic versatility and resource opportunism may reduce dependency on the permanent availability of specific nutrients, while motility may allow the exploitation of spatially dispersed resources (Keegstra *et al*., 2022). Furthermore, leaf-associated bacteria showed significantly lower temperature optima than the global reference pool. While leaf-associated bacteria experience fluctuating temperatures (Beattie & Lindow, 1995), a substantial proportion of reference pool originates from human and animal hosts (Leibniz Institute DSMZ, 2026). As temperature optima can reflect host thermal conditions (Bronikowski *et al*., 2001), habitat origin may partly explain the magnitude of observed temperature shift in phyllosphere communities. Together, lower temperature optima and reduced osmotic tolerance (Sleator & Hill, 2002) indicate macrohabitat filtering extends beyond resource-related traits to abiotic tolerance. Multicellularity and sporulation, both associated with protective strategies (Sauer *et al*., 2022; Hafdane *et al*., 2026), showed contrasting prevalence shifts in the phyllosphere compared to the reference pool. While multicellularity can provide protection while maintaining bacterial activity, sporulation enables long-term dormancy under extreme or prolonged unfavorable conditions, followed by germination and outgrowth (Filippidou *et al*., 2016; Măgălie *et al*., 2023). Higher multicellularity together with the lower sporulation may therefore indicate an advantage of protective mechanisms maintaining bacterial activity over prolonged dormancy.

Canopy position represents the second filtering level: sun and shade conditions were associated with further differentiation in bacterial trait profiles. Higher temperatures in the upper canopy were associated with higher community-weighted mean temperature optima in sun-exposed bacterial communities. This suggests that thermal differences between canopy positions contribute to community differentiation, as bacterial performance depends strongly on species-specific thermal optima (Moon *et al*., 2023). Sun-exposed bacterial communities had smaller genomes, lower GC content, and higher abundances of Gram-positive taxa, potentially suggesting stronger filtering by abiotic filters (e.g. temperature and radiation) than by resource availability compared to shaded communities. More Gram-positive taxa may indicate protection against desiccation. However, lower abundance of multicellularity under sun exposure contrasts with its potential role in desiccation protection (Sauer *et al*., 2022). While these shifts in community-weighted mean of traits support micro-niche trait filtering, the traits discussed here may be indicative for several, partly contradicting functions and ecological strategies (Ho *et al*., 2017; Treseder, 2023). Therefore, functional attributions of traits do not replace genomic characterizations, but remain powerful tools to detect ecological mechanisms of bacterial community assembly.

Differences in trait-expression and community composition were most pronounced in persistent bacteria that are best adapted to their habitat and respond to fluctuating seasonal conditions with changes in relative abundance rather than through recolonization (Maignien *et al*., 2014; Wang *et al*., 2022; Mahmoudi *et al*., 2024; Bechtold *et al*., 2024). Among bacteria dynamically colonizing leaves, seasonal turnover became more important, consistent with phenology driving compositional change in phyllosphere communities (Ginnan *et al*., 2022). Weak and inconsistent microhabitat differentiation in transient bacteria supports their role as colonizers that cannot establish but may conditionally increase in abundance (Shade *et al*., 2014). Overall, our separation of community members into groups that differ in their temporal persistence revealed different adaptations to the phyllosphere and different responses to space and time.

While these trait-based patterns provide insights into bacterial community composition, their interpretation has methodological limitations. Incomplete bacterial trait databases remain a major bottleneck for trait-based microbial ecology. However, genus-level trait inference and imputation create some methodological caveats. Aggregation across species reduces within-genus variation. This can bias actual trait differences between closely related taxa, especially when life-history strategies are driven by strain-level adaptation rather than genus-level traits (Garud *et al*., 2019). Since, species-level resolution is limited with 16S rRNA amplicon data (Johnson *et al*., 2019), we used a conservative trait-selection and focused on phylogenetically conserved traits, which reduced uncertainty connected with genus-level aggregation (Martiny *et al*., 2015; Lajoie & Kembel, 2019). Random forest based imputation introduced additional uncertainty (Stekhoven & Bühlmann, 2012). Imputation performance was high for most selected traits, particularly for genome size, GC content, 16S rRNA copy number, and temperature optimum, but was lower for NaCl tolerance, motility, and some cell-shape traits (Table S4 Imputation uncertainty was generally small relative to biological trait variation, but higher for some cell-shape traits (Table S5). These traits should therefore be interpreted with caution. Nonetheless, consistent trait shifts across community subsets and analytical approaches provide strong support for biological structuring across observed patterns.

## Conclusion

Our results demonstrate hierarchical trait filtering of leaf-associated bacterial communities across spatial and temporal scales. The phyllosphere acts as a strong filter across multiple trait dimensions, while canopy position (a proxy for temperature, humidity, and radiation) and seasonality act as additional, weaker filters shaping trait distributions. By distinguishing persistent, dynamic, and transient subsets, our approach further reveals that these filters act differently on bacterial taxa with contrasting spatiotemporal occurrence patterns. Together, these findings show how trait-based approaches can move beyond describing community composition by identifying candidate traits associated with environmental adaptation and generating hypotheses about the physiological and molecular mechanisms underlying bacterial adaptation to the phyllosphere.

## Acknowledgements

We thank Doreen Meier for project coordination. We thank Vicki Tough, Kathina Müßig, Lara Lohmann, and Alex Stylianou for supporting leaf collection as professional climbers. We also thank Esther Meißner, Sebastian Achilles, and Mona Schreiber for their help during field work. We thank Lisa Bald and Kristian Peters for their help and support with data management.

## Funding Statement

This work was funded by the LOEWE research initiative of the State of Hesse, Germany, through the Ministry of Science and Arts (HMWK), as part of the LOEWE research cluster Tree-M (LOEWE/2/15/519/03/08.001(0002)/88) and by the Deutsche Forschungsgemeinschaft (DFG, German Research Foundation, JU 2856/10-1) in the framework of RU 5571 PhytOakmeter.

## Competing interests

The authors declare no conflict of interests

## Data availability

Raw sequencing data have been deposited at the European Nucleotide Archive (ENA; accession number: [in revision]). All data and the R script used for data analysis will be made publicly available via the dataPLANT (Weil et al., 2023) publication ARChive by nfdi4plants upon publication of the manuscript [in revision].

## Author contributions

Annabell Rosemarie Wagner and Robert R. Junker designed the study. Annabell Rosemarie Wagner, Robert R. Junker, Hamed Azarbad, Anke Becker, Jörg Bendix, Nina Farwig, Alexander Goesmann, Fanhao Kong, Christian Lampei, Lars Opgenoorth, Stefan Pinkert, and Lucy Saueressig contributed to the conception of the work. Nizom Farmonov, Fanhao Kong, Eric Martiné, Anjaharinony A. N. A. Rakotomalala, Lucy Saueressig, Tobias Trauden, Fiona Ullmann, Annabell Rosemarie Wagner, and Susanne Walden conducted the field work. Analysis was carried out by Annabell Rosemarie Wagner and Robert R. Junker, with support from Alexander Lach and Stefan Janssen. The original draft was written by Annabell Rosemarie Wagner and Robert R. Junker. All authors reviewed and edited the final manuscript.

## Statement of Inclusion

The study design and sampling approach was presented and discussed within the research consortium. All consortium members who contributed to the study were given the opportunity to contribute to the manuscript and become co-author. The manuscript was circulated within the consortium, allowing sufficient time for additional contributions before submission.

## Notes

### Competing Interest Statement

The authors have declared no competing interest.

