## Supplementary Information for "Hierarchical trait filtering shapes bacterial communities across different strata of the oak phyllosphere"

### SI 1: Methods

#### Method S1: Trait data preparation and missing value imputation

The currently limited coverage of bacterial trait databases resulted in substantial amounts of missing trait information and required imputation to enable trait-based analyses across the community. Therefore, values for each trait were extracted from the database and subsequently imputed. In BactoTraits, each trait is either coded in predefined classes of numerical ranges, or coded in binary coding such as presence/absence (Laderriere et al., 2026a). Categories coded in classes were converted in numerical values by extracting the minimum and maximum. The database was aggregated from strain to the species level before imputation to minimize potential bias associated with differences in the number of strains represented per species. Missing trait values were predicted using random forest-based imputation for value prediction (missRanger v2.x; (Mayer, 2017), resulting in an average of 58.78% imputed species-level values across traits. For each strain, taxonomic identity at the phylum, class, order, family, genus, and species levels was included as categorical predictors. The number of trees was set to 200, because the out-of-bag (OOB) error, which provides an internal estimate of prediction error, stabilized in a diagnostic analysis (Table S1). For complementary binary trait pairs (e.g. Gram-positive and Gram-negative), only one trait was imputed, and the complementary trait was subsequently calculated as one minus the imputed value. Both traits were retained as separate variables in downstream analyses to allow their respective community-weighted proportions to be interpreted independently. Imputation was repeated ten times with fixed random seeds (101–110). The dataset for downstream analysis was drawn randomly from one of the ten runs. For most traits (37 out of 38), the standard deviation of the values across the ten imputation runs was smaller than the biological variation of the trait among species (mean ratio = 0.21, range: 0.07–1.16). The variance structure within and between genera varied by less than 12% across the runs (coefficient of variation). A single imputation run was considered representative for the subsequent analysis. The trait structure of the 10 single imputations was almost identical at the genus level (Mantel’s $r = 0.92–0.97$, $p = 0.001$ in each case) (Table S2). The complete validation results are presented in the supplementary analysis (Table S3 – S5). Final values for traits that were coded in numerical ranges were calculated as the ($mean = (min + max) / 2$) of the imputed minimum and maximum values.

#### Method S2:

Phylogenetic conservation was assessed by relating trait variation within genera to trait variation across genera. This means a trait is informative at genus level, if species of the same genus are more similar to each other than species in the whole dataset. Numeric trait values were min-max normalized. The mean absolute deviation (MAD) measures the average distance of trait values around their mean. The MAD reduction index quantifies how much the within-genus variation in trait values decreases relative to the global variation when species are grouped into genera:

$$MAD_{reduction,t} = 1 - \frac{MAD_{within\ genus,t}}{MAD_{global,t}}$$

The global MAD is the mean absolute deviation of all species from the global trait mean, and the within-genus MAD is the mean absolute deviation within each genus from its genus mean, averaged across all genera with more than five species. Higher values indicate lower within-genus variation relative to the global trait variation. To integrate data coverage and phylogenetic conservation into a single trait-selection criterion, a reliability index $R$ was calculated combining genus coverage and the MAD reduction index. Genus coverage $G$, the number of genera with more than five species that provide valid trait data for a given trait, was log-transformed to prevent traits with a high genus coverage from dominating. The MAD reduction index was exponentiated to reward traits with consistently low within-genus variance:

$$R = log_{10}(G + 1) \times exp(MAD\_reduction)$$

#### Method S3: Assessment of taxonomical coverage of trait annotated datasets

To assess whether the trait-annotated datasets remained representative of each community dataset, we quantified coverage as the proportion of reads, phyla, and genera retained relative to the complete bacterial community and to each subset before trait filtering. Coverage was then calculated as the proportion of reads and genera retained i) persistent, dynamic and transient subsets relative to the complete bacterial community ii) the corresponding trait intersect datasets relative to the complete bacterial community, and iii) the trait intersect datasets relative to each subset before trait filtering. These three references quantify, i) how much of the complete bacterial community each subset represents, ii) how much of the complete bacterial community each trait intersect dataset represents, and iii) how much of the original subset is retained after trait filtering. Taxonomic community composition was visualized using abundance-weighted tree maps at phylum and genus level showing the relative abundance as percentage of total reads per sample at phylum level for eight datasets: the four community datasets and all four trait intersect datasets.

### SI 2: Figures

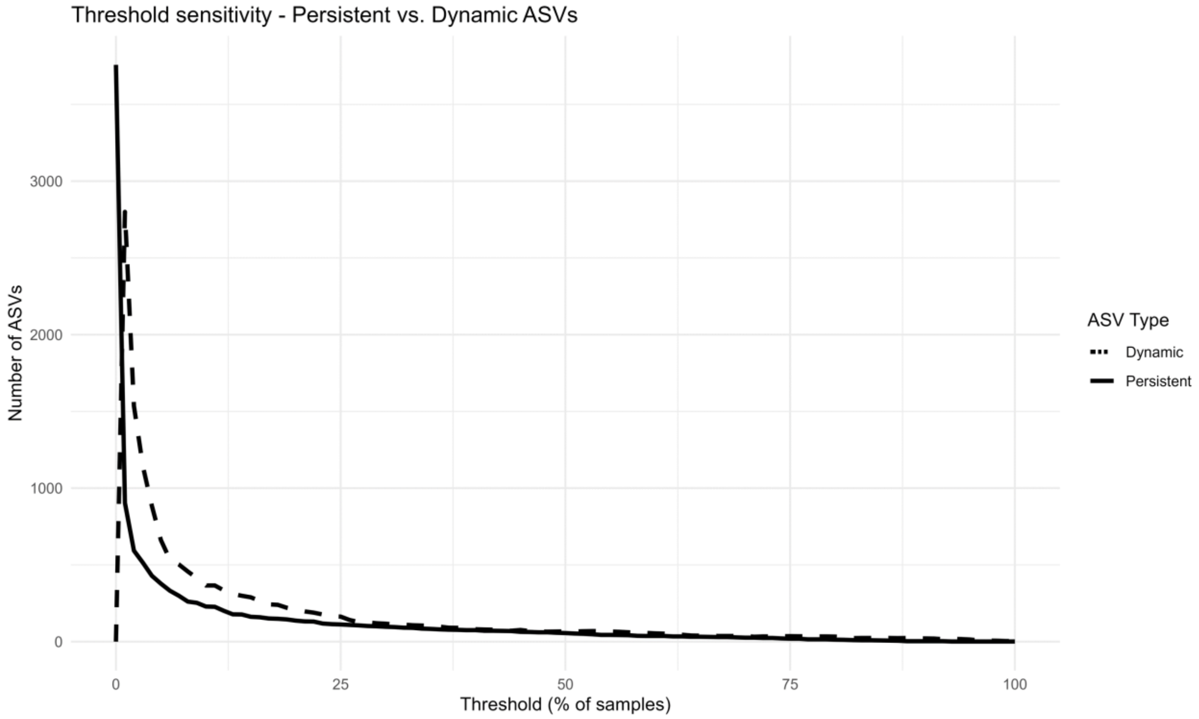


**Figure S1: Sensitivity analysis for occurrence threshold selection in persistent and dynamic community subsets.** The number of ASVs assigned to the persistent (solid line) and dynamic (dashed line) subsets is shown across occurrence thresholds from 0% to 100% of samples (1% steps). A threshold of 10% was selected as a conservative criterion, balancing community coverage with temporal persistence.

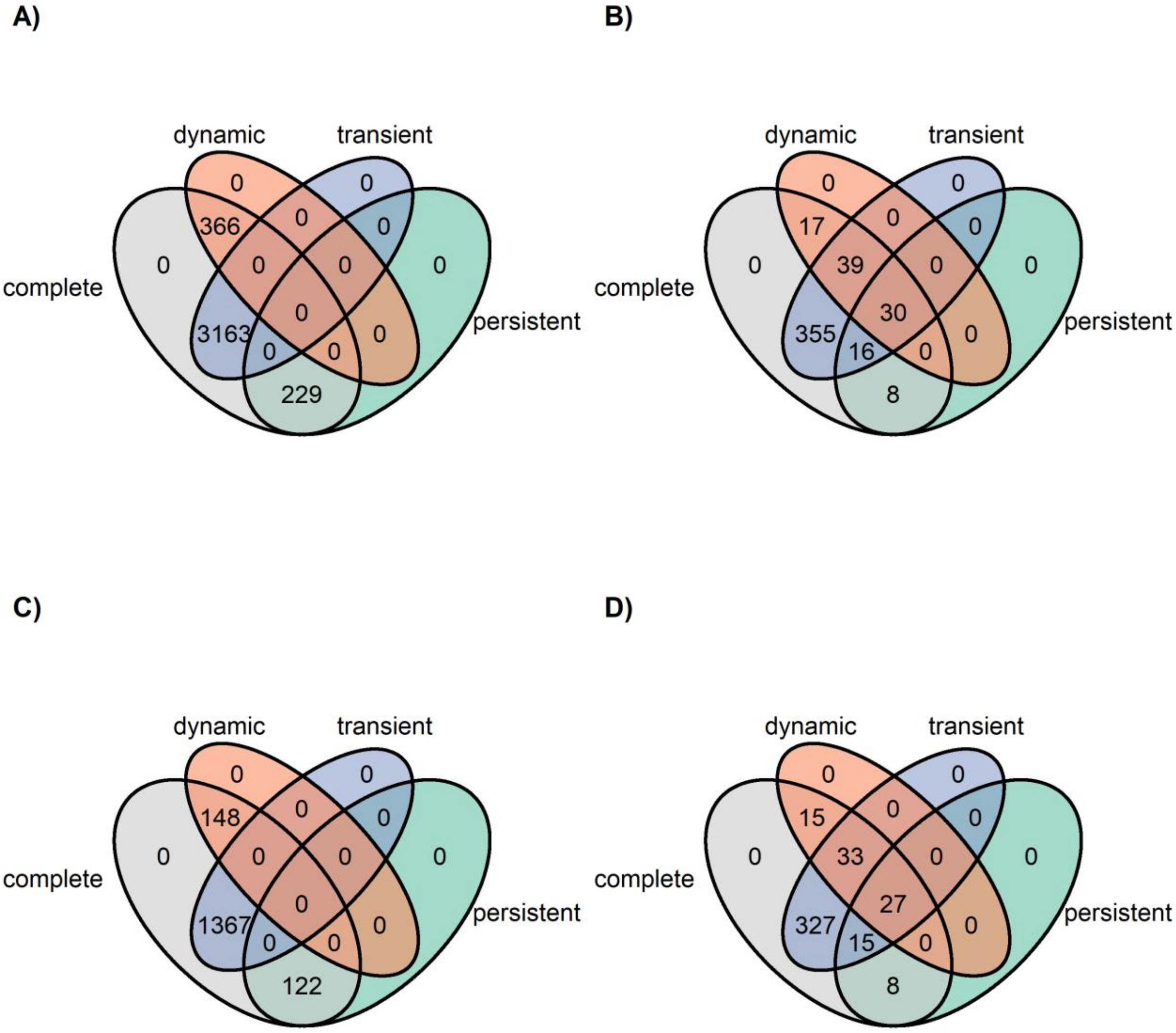


**Figure S2 Distribution and overlap of amplicon sequence variants (ASVs) and bacterial genera across community subsets before and after matching with BactoTraits.** Venn diagrams illustrate the assignment of ASVs and bacterial genera to the complete community and the persistent, dynamic, and transient subsets. (a) Distribution of all 3,758 ASVs, comprising 229 persistent, 366 dynamic, and 3,163 transient ASVs. (b) Distribution and overlap of bacterial genera across the community subsets. (c) Distribution of ASVs restricted to those assigned to genera represented in the BactoTraits database. (d) Distribution and overlap of bacterial genera shared between the SILVA-based community dataset and BactoTraits. At the ASV level, each ASV belongs exclusively to one of the three subsets, whereas bacterial genera may occur in multiple subsets because different ASVs assigned to the same genus can belong to different community categories. The complete community includes all ASVs or genera within the respective dataset. Unassigned genera were excluded from the genus-level comparisons.

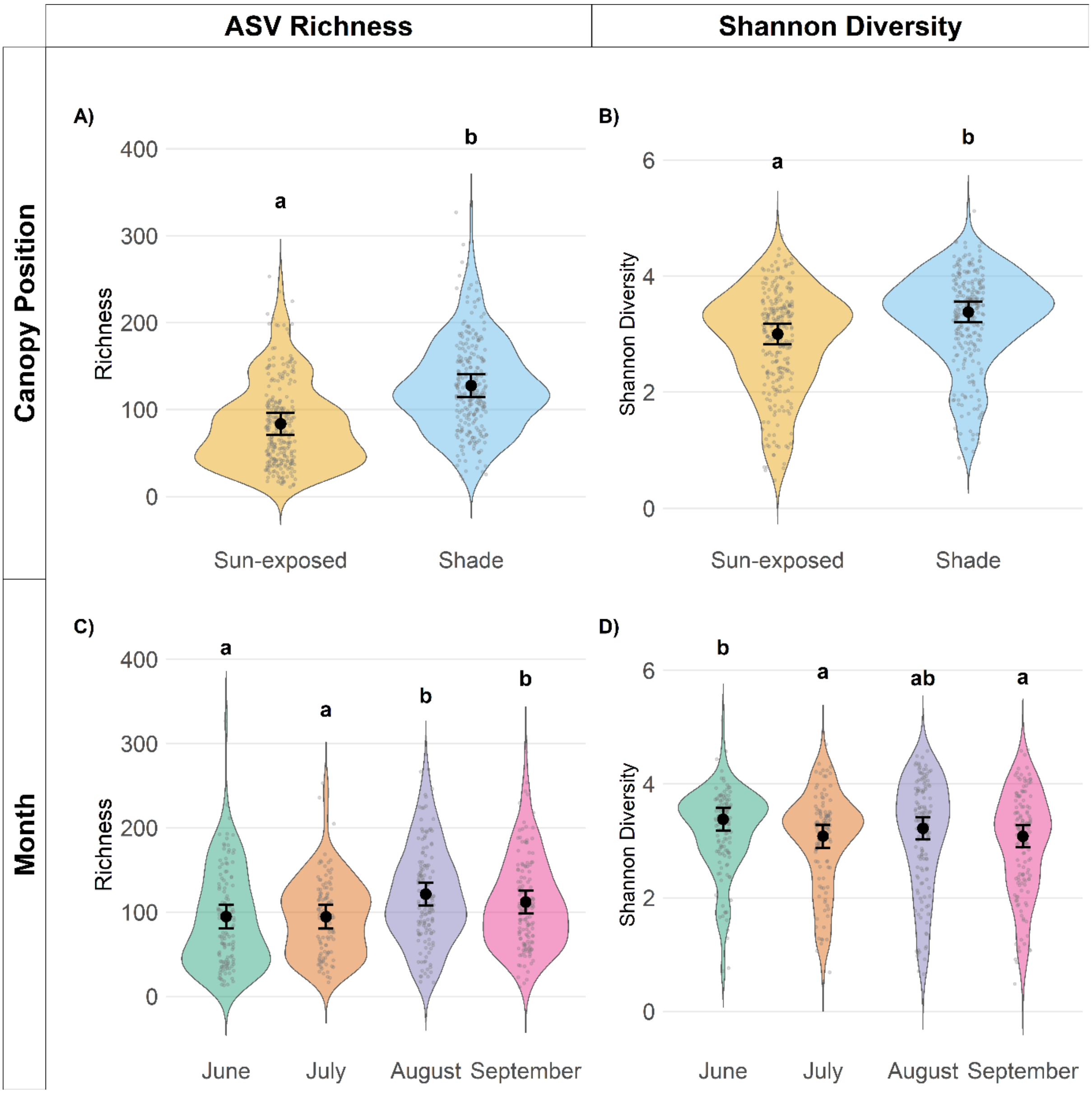


**Figure S3. Alpha diversity of phyllosphere bacterial communities across canopy positions and sampling months.** Observed ASV richness and Shannon diversity are shown by canopy position (A, C) and sampling month (B, D; June–September). Alpha diversity was calculated from unnormalized read counts of 520 samples (3,498 ASVs) rarefied to the minimum retained sequencing depth using *rtk* (9,999 iterations, fixed seed). Observed richness and Shannon diversity were averaged across iterations per sample. Effects were tested using linear mixed-effects models (lme4; Bates et al., 2015): diversity index ~ canopy position + month + year + (1|tree). Fixed effects were evaluated by type III ANOVA with Satterthwaite degrees of freedom (lmerTest (Kuznetsova et al., 2017)). Violins show data distributions, grey dots individual samples, and black points with error bars estimated marginal means (EMMs) ± 95% confidence intervals. Letters indicate significant Šidák-adjusted pairwise EMM comparisons ($\alpha = 0.05$). Shaded leaves showed nearly 1.5-fold higher richness and Shannon diversity than sun-exposed leaves ($F(1, 507.2) = 111.47$ and $F(1, 507.3) = 31.39$, both $p < 0.001$). Richness increased until August–September (F(3,

$508.6) = 9.93$, $p < 0.001$), whereas Shannon diversity peaked in June ($F(3, 509.1) = 4.29$, $p = 0.005$). Sampling year explained additional variance in both models (Table S7).

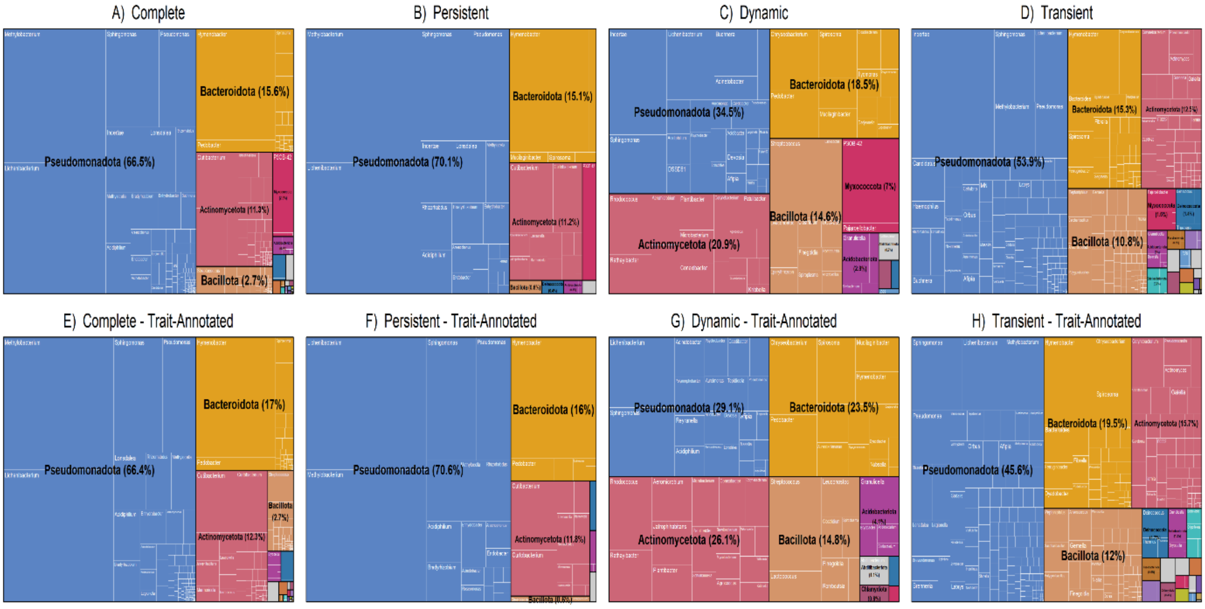


**Figure S4: Treemaps charts showing the taxonomical composition of bacterial community and its components based on genus and phylum level**. Tile size is in relation to mean relative abundance per genus averages across all samples. Phylum-Level indicate the mean relative abundance proportion within each community components. Figure A – D show the full genus level taxonomical composition of the complete bacterial community A, the persistent B, dynamic C and transient D subsets. Figures E – H showing the corresponding subset after trait annotation based on the BactoTrait database (Laderriere et al., 2026b). Only genera with available trait information were kept.

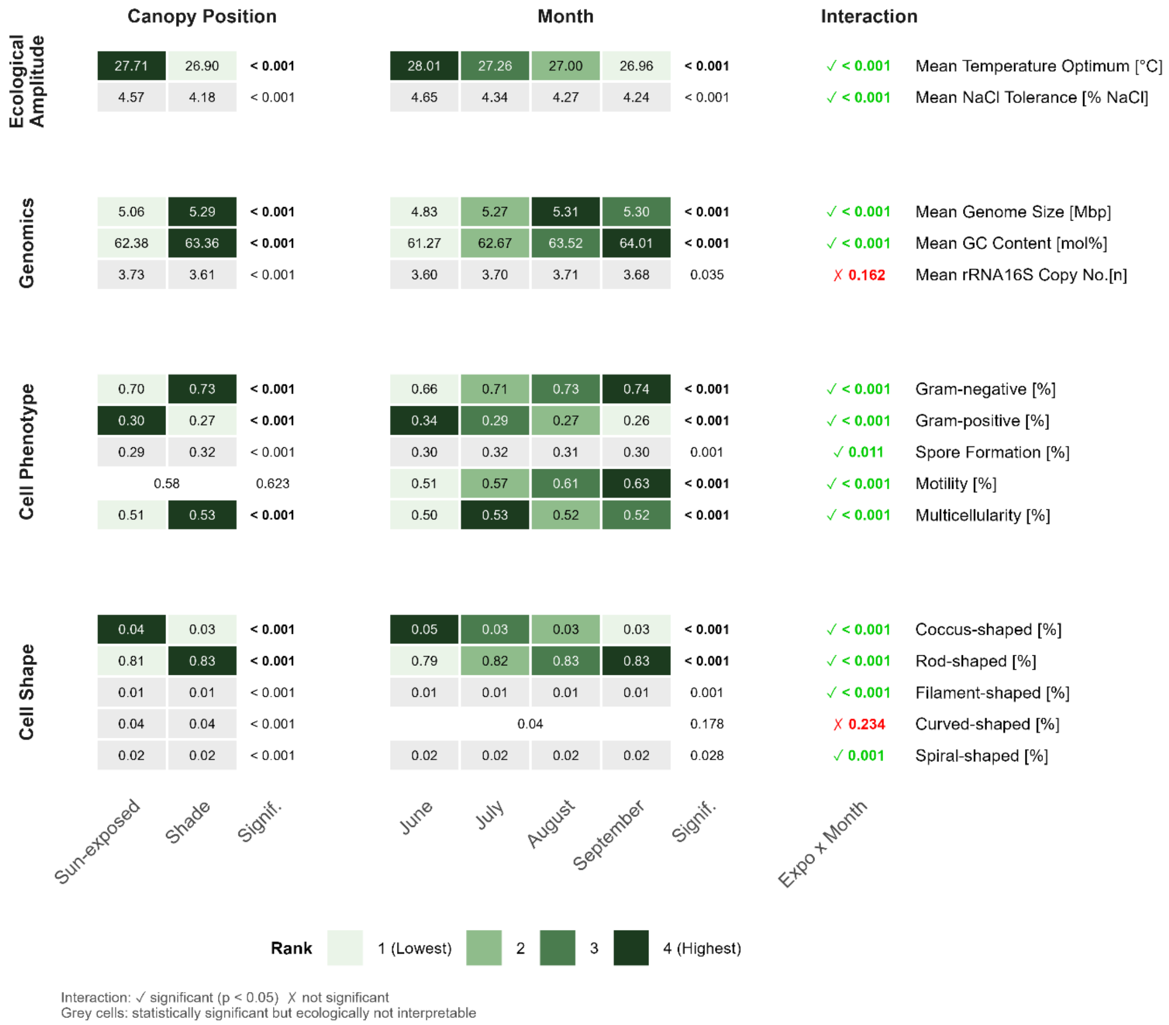


**Figure S5: Heatmap showing results of linear mixed effect models for Community weighted mean (CWM) per trait across canopy position and sampling months for persistent subset.** Values in tiles representing the estimated marginal mean (EMMs) of each group. If there was a significant effect, colors of tiles are ranked from the lowest (rank1 light green) to the highest (rank4, dark green), for canopy position only rank 1 and rank 4 is used. White tiles indicate no significant effect and showing the grand mean of the group. Grey tiles indicate statistical significance, but are considered as no ecological interpretable effect. Effects of interaction for canopy position $x$ sampling month indicated by (✓ significant, ✗ not significant) and p value with $\alpha < 0.05$. Trait units are shown in brackets in trait-labels. Traits are sorted by category.

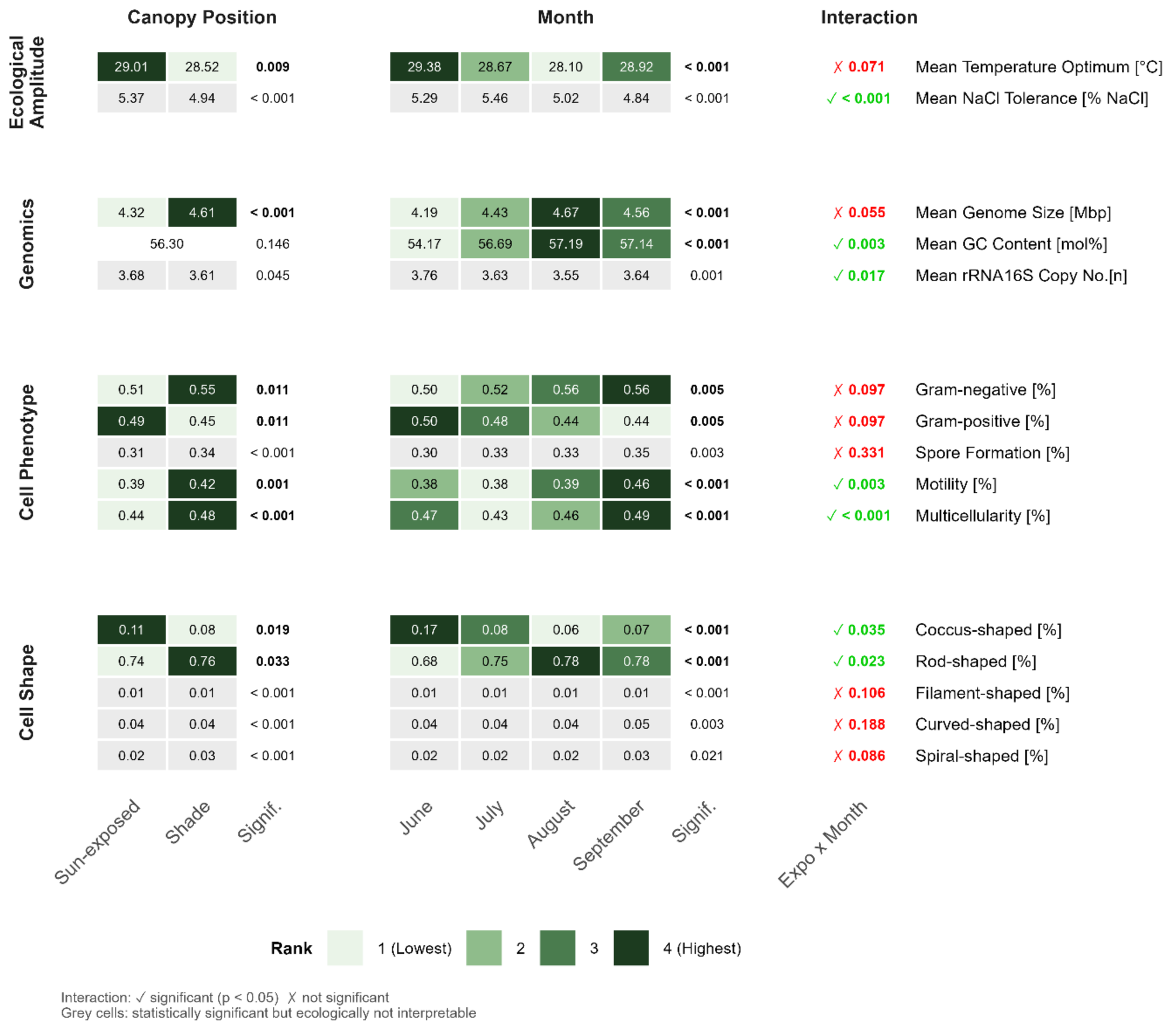


**Figure S6: Heatmap showing results of linear mixed effect models for Community weighted mean (CWM) per trait across canopy position and sampling months for dynamic subset.** Values in tiles representing the estimated marginal mean (EMMs) of each group. If there was a significant effect, colors of tiles are ranked from the lowest (rank1 light green) to the highest (rank4, dark green), for canopy position only rank 1 and rank 4 is used. White tiles indicate no significant effect and showing the grand mean of the group. Grey tiles indicate statistical significance, but are considered as no ecological interpretable effect. Effects of interaction for canopy position $x$ sampling month indicated by (✓ significant, ✗ not significant) and p value with $\alpha < 0.05$. Trait units are shown in brackets in trait-labels. Traits are sorted by category.

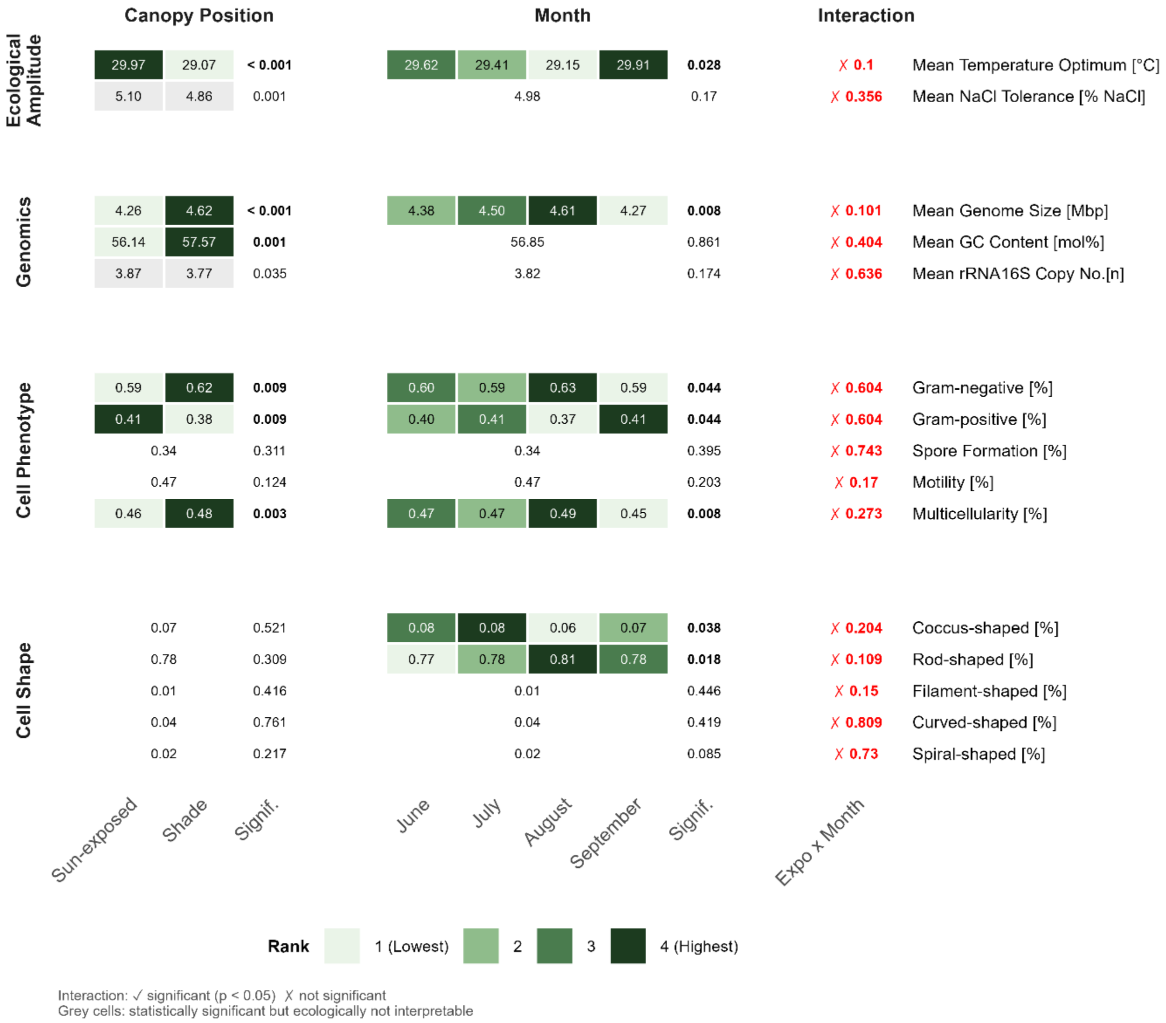


**Figure S7: Heatmap showing results of linear mixed effect models for Community weighted mean (CWM) per trait across canopy position and sampling months for transient subset.** Values in tiles representing the estimated marginal mean (EMMs) of each group. If there was a significant effect, colors of tiles are ranked from the lowest (rank1 light green) to the highest (rank4, dark green), for canopy position only rank 1 and rank 4 is used. White tiles indicate no significant effect and showing the grand mean of the group. Grey tiles indicate statistical significance, but are considered as no ecological interpretable effect. Effects of interaction for canopy position $x$ sampling month indicated by (✓ significant, ✗ not significant) and p value with $\alpha < 0.05$. Trait units are shown in brackets in trait-labels.

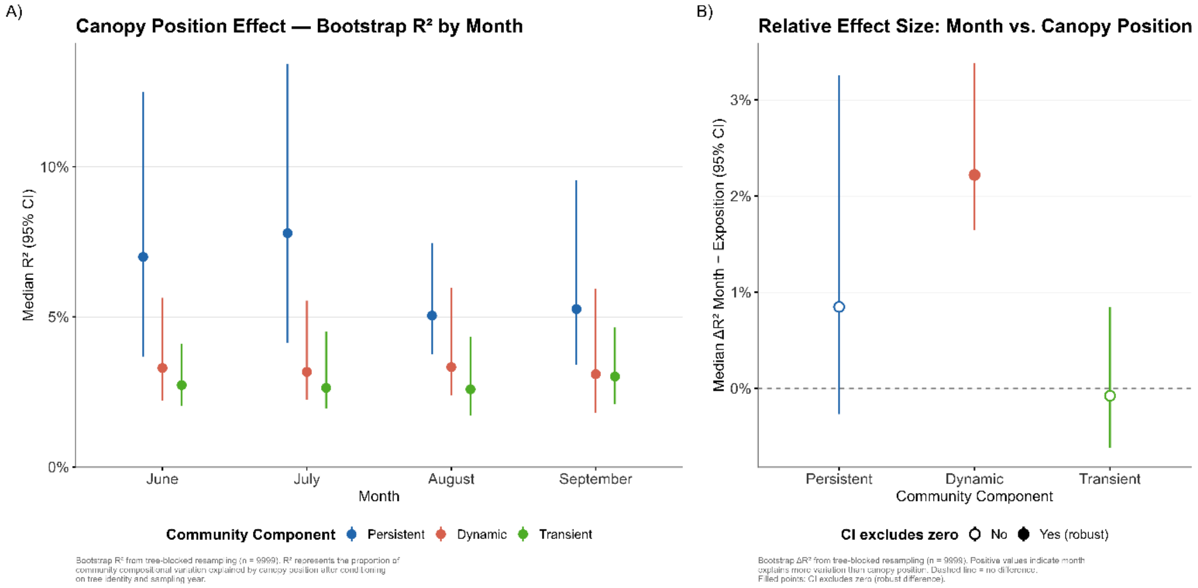


**Figure S8. Influence of canopy position and month on bacterial communities based on bootstrapping results.** A) Proportion of variance explained ($R^2$) of canopy position (sun-exposed vs. shade) on bacterial community composition, shown separately for each month and community subset (Persistent, Dynamic, Transient). $R^2$ values and 95% confidence intervals (CI) were calculated using tree-blocked bootstrap with 9999 iterations, while controlling for differences between individual trees and sampling years. B) Relative contribution of month versus canopy position ($\Delta R^2$, calculated as month effect minus canopy position effect) for each community subset. Positive values indicate that the month has a stronger influence on community composition than the canopy position, whereas negative values would indicate that canopy position has a stronger effect then month. The dashed line represents no difference between the two effects. Filled points indicate robust, statistically significant differences where the 95% CI does not overlap with zero.

### SI 3: Tables

**Table S1: Preanalysis of tree number for missRanger imputation.** Mean out-of-bag (OOB) error and standard deviation (SD) across three random seeds (101–103) for tree numbers ranging from 100 to 1000 in hundred steps. Analysis was run on a random subsample of 10,000 rows from the pre-imputation dataset, using the same response formula as the final imputation, where taxonomy columns were included as predictors only. Mean OOB error fluctuates within a narrow range from 200 trees onward, without a clear further systematic trend up to 1000 trees, consistent with evidence that random forest performance gains for error-based measures such as MSE decrease continuously with additional trees without a strict plateau, though the rate of improvement diminishes substantially beyond a few hundred trees (Oshiro et al., 2012; Probst & Boulesteix, n.d.). This supports the choice of number of trees = 200 for the final imputation.

| Number of trees | Mean OOB error | Mean SD OOB error |
| --- | --- | --- |
| 100 | 1.08725781 | 2.32201859 |
| 200 | 1.02936546 | 2.1980839 |
| 300 | 1.04776752 | 2.29075105 |
| 400 | 1.0004391 | 2.1256702 |
| 500 | 1.00298699 | 2.14971598 |
| 600 | 1.02640944 | 2.25413056 |
| 700 | 1.00298154 | 2.1716887 |
| 800 | 1.03546312 | 2.28272611 |
| 900 | 0.99378626 | 2.16313342 |
| 1000 | 0.9839701 | 2.12995625 |

**Table S2: Results of pairwise manteltest to test for consistent structure across imputation runs**. Mantel tests were performed on genus-level using Euclidean distances based on 18 selected traits across all pairwise combinations of 10 imputation runs (45 comparisons). Mantel $r$ = Pearson correlation coefficient between distance matrices; $p$ = permutation-based significance (999 permutations). All comparisons were significant with $p = 0.001$ with Mantel $r$ ranging from 0.915 to 0.974, which indicates high consistency of trait structure across imputation runs. Analyses were restricted to the trait variables used in the main manuscript analyses: Min and Max values of genome size, GC content, rRNA16S copy number, temperature optimum, and NaCl/halophily tolerance, as well as the binary traits Gram staining (negative/positive), spore formation (yes/no), motility (yes/no), and multicellularity (yes/no).

| Run | Run | mantel_r | p_value |
| --- | --- | --- | --- |
| 1 | 2 | 0.9691 | 0.001 |
| 1 | 3 | 0.9466 | 0.001 |
| 1 | 4 | 0.9471 | 0.001 |
| 1 | 5 | 0.9471 | 0.001 |
| 1 | 6 | 0.9458 | 0.001 |
| 1 | 7 | 0.9444 | 0.001 |
| 1 | 8 | 0.942 | 0.001 |
| 1 | 9 | 0.9371 | 0.001 |
| 1 | 10 | 0.9153 | 0.001 |
| 2 | 3 | 0.954 | 0.001 |
| 2 | 4 | 0.9489 | 0.001 |
| 2 | 5 | 0.9536 | 0.001 |
| 2 | 6 | 0.9565 | 0.001 |
| 2 | 7 | 0.9471 | 0.001 |
| 2 | 8 | 0.9499 | 0.001 |
| 2 | 9 | 0.9457 | 0.001 |
| 2 | 10 | 0.9312 | 0.001 |
| 3 | 4 | 0.9641 | 0.001 |
| 3 | 5 | 0.9602 | 0.001 |
| 3 | 6 | 0.9654 | 0.001 |
| 3 | 7 | 0.9592 | 0.001 |
| 3 | 8 | 0.9617 | 0.001 |
| 3 | 9 | 0.9647 | 0.001 |
| 3 | 10 | 0.9454 | 0.001 |

| | | | |
| --- | --- | --- | --- |
| 4 | 5 | 0.9642 | 0.001 |
| 4 | 6 | 0.9593 | 0.001 |
| 4 | 7 | 0.9737 | 0.001 |
| 4 | 8 | 0.9637 | 0.001 |
| 4 | 9 | 0.9736 | 0.001 |
| 4 | 10 | 0.9453 | 0.001 |
| 5 | 6 | 0.963 | 0.001 |
| 5 | 7 | 0.962 | 0.001 |
| 5 | 8 | 0.9686 | 0.001 |
| 5 | 9 | 0.9619 | 0.001 |
| 5 | 10 | 0.952 | 0.001 |
| 6 | 7 | 0.9618 | 0.001 |
| 6 | 8 | 0.9656 | 0.001 |
| 6 | 9 | 0.9619 | 0.001 |
| 6 | 10 | 0.9542 | 0.001 |
| 7 | 8 | 0.9625 | 0.001 |
| 7 | 9 | 0.9717 | 0.001 |
| 7 | 10 | 0.95 | 0.001 |
| 8 | 9 | 0.9589 | 0.001 |
| 8 | 10 | 0.9496 | 0.001 |
| 9 | 10 | 0.9483 | 0.001 |

**Table S3: Stability of random forest imputation performance across repeated imputation runs.** To assess whether the random forest models used for trait imputation (missRanger) produced stable performance independent of the random seed, imputation was repeated across ten independent runs. For each trait, the out-of-bag (OOB) $R^2$ was recorded in every run as a measure of model prediction accuracy. The table reports the mean, standard deviation (SD), and coefficient of variation (CV) of the OOB $R^2$ across the ten runs for each trait. A low CV indicates that model performance was consistent across runs, supporting the reliability of the imputed values regardless of the specific random seed used. Analyses were restricted to the trait variables used in the main manuscript analyses: Min and Max values of genome size, GC content, rRNA16S copy number, temperature optimum, and NaCl/halophily tolerance, as well as the binary traits Gram staining (negative/positive), spore formation (yes/no), motility (yes/no), and multicellularity (yes/no). Traits are sorted in alphabetically order.

| Variable | mean_OOB_R2 | sd_OOB_R2 | cv_OOB_R2 |
| --- | --- | --- | --- |
| Min_temperature_opt | 0.976759398 | 0.00148578 | 0.00152113 |
| Min_temperature_delta | 0.9768033 | 0.00211414 | 0.002164344 |
| Min_rRNA16S | 0.982320449 | 0.00241719 | 0.002460697 |
| Min_halophily_opt | 0.941024577 | 0.00456357 | 0.00484958 |
| Min_halophily_delta | 0.980767508 | 0.0014142 | 0.00144193 |
| Min_genome_size | 0.990768121 | 0.00099571 | 0.001004992 |
| Min_gc_content | 0.986817662 | 0.00176727 | 0.00179088 |
| Max_temperature_opt | 0.976728799 | 0.00134028 | 0.001372212 |
| Max_temperature_delta | 0.977124562 | 0.00241959 | 0.00247623 |
| Max_rRNA16S | 0.982391208 | 0.00240377 | 0.002446855 |
| Max_pH_opt | 0.963129746 | 0.00238394 | 0.002475201 |
| Max_halophily_opt | 0.95093082 | 0.00449718 | 0.004729244 |
| Max_halophily_delta | 0.978438136 | 0.00257272 | 0.002629411 |
| Max_genome_size | 0.990696338 | 0.00105886 | 0.001068807 |
| Max_gc_content | 0.985546061 | 0.00202859 | 0.002058344 |
| cell_shape_spiral_shaped | 0.464580514 | 0.03298405 | 0.070997483 |
| cell_shape_rod_shaped | 0.949016581 | 0.00219305 | 0.00231087 |
| cell_shape_pleomorphic_shaped | 0.316748196 | 0.04668643 | 0.147392889 |
| cell_shape_ovoid_shaped | 0.736984199 | 0.01682158 | 0.02282488 |
| cell_shape_filament_shaped | 0.666887184 | 0.02003891 | 0.03004843 |
| cell_shape_curved_shaped | 0.289144131 | 0.04458211 | 0.154186444 |
| cell_shape_coccus_shaped | 0.865340437 | 0.00562968 | 0.006505743 |

| | | | |
|---|---|---|---|
| Bin_spore_yes | 0.817877122 | 0.01170098 | 0.014306528 |
| Bin_multicellular_yes | 0.875038907 | 0.03925715 | 0.044863322 |
| Bin_motility_yes | 0.541758636 | 0.03194601 | 0.058967231 |
| Bin_gram_negative | 0.848989278 | 0.01562571 | 0.018405078 |

**Table S4: Imputation uncertainty relative to biological trait variance.** To evaluate whether imputation uncertainty was small relative to genuine biological variation, trait values were compared across the same ten independent missRanger imputation runs described above. For each trait, the standard deviation (SD) across runs was calculated per strain and averaged across all strains (mean SD, normalized values), providing a measure of imputation uncertainty. This was compared to the global mean absolute deviation (MAD) of the trait in the pre-imputation dataset, which reflects the overall biological variance of that trait across all strains. The ratio of imputation SD to biological MAD (ratio SD/MAD) indicates how large imputation uncertainty is relative to genuine trait variation; low ratios indicate that imputation uncertainty is small compared to biological variance. The coefficient of variation (CV) is reported as a supplementary metric. Analyses were restricted to the trait variables used in the main manuscript analyses: Min and Max values of genome size, GC content, rRNA16S copy number, temperature optimum, and NaCl/halophily tolerance, as well as the binary traits Gram staining (negative/positive), spore formation (yes/no), motility (yes/no), and multicellularity (yes/no). Traits are sorted in alphabetically order.

| Trait | mean_SD_norm | global_MAD_pre | ratio_SD_MAD | mean_CV |
|---|---|---|---|---|
| Min_temperature_opt | 0.01715696 | 0.11769637 | 0.14577304 | 0.02744821 |
| Min_rRNA16S | 0.04745729 | 0.30290189 | 0.15667545 | 0.24591858 |
| Min_halophily_delta | 0.05478621 | 0.39117054 | 0.1400571 | 0.19569349 |
| Min_genome_size | 0.02180532 | 0.23553041 | 0.09257964 | 0.06651694 |
| Min_gc_content | 0.02298473 | 0.30985071 | 0.07418001 | 0.04836717 |
| Max_temperature_opt | 0.01743861 | 0.11604518 | 0.15027432 | 0.02776885 |
| Max_rRNA16S | 0.04862877 | 0.30290189 | 0.16054296 | 0.25259051 |
| Max_halophily_delta | 0.04450521 | 0.32541291 | 0.13676535 | 0.09774741 |
| Max_genome_size | 0.02153585 | 0.23922059 | 0.09002506 | 0.35935575 |
| Max_gc_content | 0.02133854 | 0.28858385 | 0.07394224 | 0.04286562 |
| cell_shape_spiral_shaped | 0.0158731 | 0.01615972 | 0.98226334 | 0.9282063 |
| cell_shape_rod_shaped | 0.05277798 | 0.27884008 | 0.18927688 | 0.07933875 |
| cell_shape_filament_shaped | 0.00913997 | 0.01848675 | 0.49440668 | 0.88514615 |
| cell_shape_curved_shaped | 0.02278661 | 0.01047924 | 2.17445349 | 1.00385743 |
| cell_shape_coccus_shaped | 0.01433529 | 0.16514948 | 0.08680192 | 0.69038702 |
| Bin_spore_yes | 0.07508637 | 0.43594669 | 0.17223749 | 0.39064024 |
| Bin_spore_no | 0.07508637 | 0.43594669 | 0.17223749 | 0.2491399 |
| Bin_multicellular_yes | 0.10036937 | 0.38613317 | 0.25993459 | 0.31253595 |
| Bin_multicellular_no | 0.10036937 | 0.38613317 | 0.25993459 | 0.24972524 |
| Bin_motility_yes | 0.05808556 | 0.47001963 | 0.12358113 | 0.20676872 |

| | | | | |
| --- | --- | --- | --- | --- |
| Bin_motility_no | 0.05808556 | 0.47001963 | 0.12358113 | 0.14738333 |
| Bin_gram_positive | 0.07359433 | 0.47142414 | 0.15611066 | 0.19918703 |
| Bin_gram_negative | 0.07359433 | 0.47142414 | 0.15611066 | 0.25640632 |

**Table S5: Within- and between-genus variance structure before and after imputation.** To assess whether genus-level trait aggregation preserved meaningful biological variance structure after imputation, within- and between-genus variance were compared between the pre-imputation dataset and the mean across ten independent missRanger imputation runs described above. For each trait and dataset, the following metrics are reported: global mean absolute deviation (global MAD mean), the overall variance of the trait across all strains; within-genus MAD (within MAD mean), the average variance among strains belonging to the same genus; between-genus variance (between genus var), the variance among genus-level mean trait values; and the reduction index (reduction index mean), calculated as 1 minus the ratio of within-genus MAD to global MAD, where higher values indicate that most of the trait variance is explained by genus identity rather than by variation among strains within the same genus. Analyses were restricted to the trait variables used in the main manuscript analyses: Min and Max values of genome size, GC content, rRNA16S copy number, temperature optimum, and NaCl/halophily tolerance, as well as the binary traits Gram staining (negative/positive), spore formation (yes/no), motility (yes/no), and multicellularity (yes/no). Table is sorted in sorted in alphabetically order of traits.

| Imputation State | Trait | global_MAD_mean | within_MAD_mean | between_genus_var | reduction_index_mean |
|---|---|---|---|---|---|
| Pre | Min_temperature_opt | 0.117696371 | 0.073850091 | 0.029637421 | 0.372537229 |
| Mean_Run1_10 | Min_temperature_opt | 0.097126976 | 0.064754936 | 0.014437624 | 0.331909838 |
| Pre | Min_rRNA16S | 0.302901888 | 0.073072385 | 0.103874028 | 0.7587589 |
| Mean_Run1_10 | Min_rRNA16S | 0.1989145 | 0.143264455 | 0.043230054 | 0.279550515 |
| Pre | Min_halophily_delta | 0.391170542 | 0.251689989 | 0.135676356 | 0.356572232 |
| Mean_Run1_10 | Min_halophily_delta | 0.261609492 | 0.210710943 | 0.054209006 | 0.194229589 |
| Pre | Min_genome_size | 0.235530408 | 0.060453219 | 0.063628008 | 0.743331573 |
| Mean_Run1_10 | Min_genome_size | 0.226581756 | 0.088710219 | 0.055120889 | 0.608470997 |
| Pre | Min_gc_content | 0.309850706 | 0.069179999 | 0.101851624 | 0.776731189 |
| Mean_Run1_10 | Min_gc_content | 0.248862689 | 0.127566959 | 0.06477061 | 0.487263433 |
| Pre | Max_temperature_opt | 0.116045184 | 0.070694806 | 0.028263345 | 0.390799315 |
| Mean_Run1_10 | Max_temperature_opt | 0.097137971 | 0.063862561 | 0.01415766 | 0.341106108 |

| | | | | | |
|---|---|---|---|---|---|
| Pre | Max_rRNA16S | 0.302901888 | 0.073072385 | 0.103874028 | 0.7587589 |
| Mean_Run1_10 | Max_rRNA16S | 0.199975669 | 0.144615292 | 0.043884723 | 0.276587131 |
| Pre | Max_halophily_delta | 0.325412906 | 0.205650237 | 0.103734648 | 0.368032942 |
| Mean_Run1_10 | Max_halophily_delta | 0.20812201 | 0.169047071 | 0.037446145 | 0.187513818 |
| Pre | Max_genome_size | 0.23922059 | 0.061073704 | 0.064163736 | 0.744697125 |
| Mean_Run1_10 | Max_genome_size | 0.230359088 | 0.08942339 | 0.055720536 | 0.611790584 |
| Pre | Max_gc_content | 0.288583846 | 0.071074283 | 0.094296451 | 0.753713578 |
| Mean_Run1_10 | Max_gc_content | 0.225313192 | 0.121690594 | 0.057641215 | 0.459736506 |
| Pre | Bin_spore_yes | 0.435946692 | 0.051062461 | 0.160256602 | 0.882869942 |
| Mean_Run1_10 | Bin_spore_yes | 0.333245326 | 0.21001684 | 0.085433295 | 0.369780552 |
| Pre | Bin_spore_no | 0.435946692 | 0.051062461 | 0.160256602 | 0.882869942 |
| Mean_Run1_10 | Bin_spore_no | 0.333245326 | 0.21001684 | 0.085433295 | 0.369780552 |
| Pre | Bin_multicellular_yes | 0.386133166 | 0.144399958 | 0.175640231 | 0.62603586 |
| Mean_Run1_10 | Bin_multicellular_yes | 0.224150293 | 0.157774098 | 0.049907693 | 0.295565311 |
| Pre | Bin_multicellular_no | 0.386133166 | 0.144399958 | 0.175640231 | 0.62603586 |
| Mean_Run1_10 | Bin_multicellular_no | 0.224150293 | 0.157774098 | 0.049907693 | 0.295565311 |
| Pre | Bin_motility_yes | 0.470019626 | 0.182785758 | 0.205825055 | 0.61111037 |
| Mean_Run1_10 | Bin_motility_yes | 0.306496131 | 0.22830914 | 0.084526065 | 0.253931172 |
| Pre | Bin_motility_no | 0.470019626 | 0.182785758 | 0.205825055 | 0.61111037 |
| Mean_Run1_10 | Bin_motility_no | 0.306496131 | 0.22830914 | 0.084526065 | 0.253931172 |
| Pre | Bin_gram_positive | 0.471424142 | 0.024536867 | 0.209518285 | 0.94795161 |

| | | | | | |
|---|---|---|---|---|---|
| Mean_Run1_10 | Bin_gram_positive | 0.330845382 | 0.218067981 | 0.098058908 | 0.339187975 |
| Pre | Bin_gram_negative | 0.471424142 | 0.024536867 | 0.209518285 | 0.94795161 |
| Mean_Run1_10 | Bin_gram_negative | 0.330845382 | 0.218067981 | 0.098058908 | 0.339187975 |

**Table S6: Bacterial traits considered in this study. The traits are clustered in four categories: ecological amplitude, genomics, cell phenotype and cell shape.** For each of the traits, their unit as well as their importance in an ecological context is given. Traits are sorted by category.

| Category | Trait | Ecological Meaning |
| --- | --- | --- |
| Ecological Amplitude | Temperature Mid [°C] | Temperature optimum for growth (Moon et al., 2023) |
| | NaCl Tolerance Mid [%] | Osmotic stress (osmoadaptation) strategies (Sleator & Hill, 2002) |
| Genomics | Genome Size Mid [Mbp] | Metabolic versatility (larger genome size, Westoby et al., 2021) and replication efficiency (smaller genome size, Sabath et al., 2013) |
| | GC Content Mid [mol%] | Resource acquisition. High GC content is associated with generalist species occurring across diverse habitats and has been linked to resource opportunism (Aliperti et al., 2023; Kim et al., 2026) |
| | rRNA 16S Copy No. (RRN) | Growth rate (high rRNA number enables fast ribosome biosynthesis and a rapid growth, Nemergut et al., 2016) |
| Cell Phenotype | Gram-negative [%] | Carbon source utilization, Gram-negative bacteria tend to use labile, plant-based carbon sources as their primary energy source (Fanin et al., 2019; Kramer & Gleixner, 2008)- |
| | Gram-positive [%] | Carbon source utilization & protection against desiccation, Gram-positive bacteria tend to use complex carbon sources (Kramer & Gleixner, 2008; Fanin et al., 2019). Their cell walls have been linked to protection against desiccation (Nocker et al., 2012). |
| | Spore Formation [%] | Stress resistance and dispersal, spores enable stress-resistance and aerial dispersal (Hafdane et al., 2026) (Echeñique-Subiabre et al., 2025). |
| | Motility [%] | Nutrient acquisition, motility increases nutrient encounter (Keegstra et al., 2022) |

| | | |
| --- | --- | --- |
| | Multicellularity [%] | Stress tolerance, multicelluraity protects against desiccation, toxic compounds, and predation by protozoa (Sauer et al., 2022) |
| Cell Shape | Coccus-shaped [%] | Predation protection, low surface-to-volume ratio offers advantages in accessing pores and consequently protection from predators (Young, 2007) |
| | Rod-shaped [%] | Resource efficiency, optimal length-to-diameter ratio with best balance between nutrient uptake and swimming efficiency (Young, 2007) |
| | Filament-shaped [%] | Predation protection, increases the cells' resistance to predators once their length exceeds the predators' ability to absorb them (Young, 2007) |
| | Curved-shaped [%] | Resource acquisition, promotes circular near surface swimming and thus motility (Young, 2007) |
| | Spiral-shaped [%] | Resource acquisition ,enables motility in viscous media through spiral-shaped movement (Young, 2007). |

**Table S7. Results of linear mixed-effects models (LMER) for alpha-diversity indices and associated post-hoc comparisons.** (a) Fixed effects of canopy position, sampling month, and sampling year on ASV richness and Shannon diversity were tested using Type III F-tests with Satterthwaite-approximated degrees of freedom. Numerator and denominator df denote the corresponding degrees of freedom, $F$ value the F-statistic, and $p$ value the statistical significance of each fixed effect. (b) Pairwise comparisons of estimated marginal means for canopy position and sampling month. Estimate denotes the estimated difference between the first and second group in each contrast, SE the standard error, df the degrees of freedom, and $t$ ratio the test statistic. Reported $p$ values are Šidák -adjusted for multiple comparisons.

| a) | | | | | | | |
| --- | --- | --- | --- | --- | --- | --- | --- |
| **Diversity indices** | **Effect** | **Sum of Squares** | **Mean square** | **Numerator df** | **Demoniator df** | **F value** | **P value** |
| Richness | exposition | 349110.729 | 349110.729 | 1 | 507.201401 | 113.01462 | 5.75E-24 |
| | month | 97370.6325 | 32456.8775 | 3 | 508.55517 | 10.5069864 | 1.03E-06 |
| | samplingyear | 20494.8806 | 20494.8806 | 1 | 507.939423 | 6.6346318 | 0.01028303 |
| Shannon | exposition | 16.9929159 | 16.9929159 | 1 | 507.277384 | 28.6139825 | 1.34E-07 |
| | month | 8.73430095 | 2.91143365 | 3 | 509.162251 | 4.90249654 | 0.00228358 |
| | samplingyear | 58.5162593 | 58.5162593 | 1 | 508.377925 | 98.5341906 | 2.41E-21 |
| b) | | | | | | | |
| **Diversity index** | **Factor** | **Contrast** | **Estimate** | **SE** | **df** | **t ratio** | **Adjusted p value** |
| Richness | Canopy position | Sun-exposed − Shade | -51.83 | 4.88 | 507.03 | -10.63 | **< 0.001** |
| Shannon | Canopy position | Sun-exposed − Shade | -0.362 | 0.068 | 507.04 | -5.35 | **< 0.001** |
| Richness | Month | June − July | 0.77 | 7.41 | 509.16 | 0.1 | 1 |
| | | June − August | -31.26 | 6.84 | 507.69 | -4.57 | **< 0.001** |
| | | June − September | -21.35 | 6.84 | 507.68 | -3.12 | **0.01** |
| | | July − August | -32.03 | 7.15 | 509.81 | -4.48 | **< 0.001** |

| | | | | | | | |
|---|---|---|---|---|---|---|---|
| | | July − September | -22.11 | 7.15 | 509.81 | -3.09 | **0.011** |
| | | August − September | 9.91 | 6.57 | 507 | 1.51 | 0.433 |
| Shannon | Month | June − July | 0.325 | 0.103 | 510.13 | 3.16 | **0.009** |
| | | June − August | 0.163 | 0.095 | 508.03 | 1.72 | 0.313 |
| | | June − September | 0.318 | 0.095 | 508.03 | 3.36 | **0.005** |
| | | July − August | -0.162 | 0.099 | 510.96 | -1.63 | 0.363 |
| | | July − September | -0.006 | 0.099 | 510.97 | -0.06 | 1 |
| | | August − September | 0.155 | 0.091 | 507.01 | 1.7 | 0.323 |

**Table S8: Ranges of estimated marginal mean (EMM) predicted by Liniear mixed effect models between groups of for canopy position and month across community components and trait categories.** EMM Range Canopy Position is definied as absolute difference between mean EMM of sun-exposed and shade communities, averaged across all sampling months. EMM Range Month is definied as difference between maximum and minimum monthly mean EMM, averaged across both canopy positions. Values are based on linear mixed-effects models: $trait \sim canopy\ position \times sampling\ month + sampling\ year + (1 \mid tree\ identity)$. Traits are sorted by category.

| Traits | Canopy Position | Month | Canopy Position | Month |
| --- | --- | --- | --- | --- |
| | **EMM_Range** | **EMM_Range** | **EMM_Range** | **EMM_Range** |
| | **Complete** | | **Dynamic** | |
| **Ecological Amplitude** | | | **Ecological Amplitude** | |
| Temperature Mid [°C] | 0.9036 | 1.1577 | 0.4981 | 1.2763 |
| NaCl Tolerance Mid [% NaCl] | 0.3802 | 0.4314 | 0.4381 | 0.617 |
| **Genomics** | | | **Genomics** | |
| Genome Size Mid [Mbp] | 0.2745 | 0.5212 | 0.2914 | 0.4726 |
| GC Content Mid [mol%] | 1.4756 | 3.0398 | 0.7919 | 3.0226 |
| rRNA16S Copy No. Mid [n] | 0.133 | 0.0685 | 0.0753 | 0.2091 |
| **Cell Phenotype** | | | **Cell Phenotype** | |
| Gram-negative [%] | 0.0343 | 0.0804 | 0.0385 | 0.0657 |
| Gram-positive [%] | 0.0343 | 0.0804 | 0.0385 | 0.0657 |
| Spore Formation [%] | 0.0215 | 0.0269 | 0.0346 | 0.05 |
| Motility [%] | 0.0096 | 0.1155 | 0.0356 | 0.0762 |
| Multicellularity [%] | 0.0239 | 0.0248 | 0.0347 | 0.0607 |
| **Cell Shape** | | | **Cell Shape** | |
| Coccus-shaped [%] | 0.012 | 0.0332 | 0.024 | 0.1029 |
| Rod-shaped [%] | 0.0171 | 0.0531 | 0.0241 | 0.103 |
| Filament-shaped [%] | 0.0012 | 0.0012 | 0.0027 | 0.0031 |
| Curved-shaped [%] | 0.0061 | 0.0023 | 0.0062 | 0.0079 |
| Spiral-shaped [%] | 0.0026 | 0.0015 | 0.0039 | 0.0044 |
| | **Persistent** | | **Transient** | |
| **Ecological Amplitude** | | | **Ecological Amplitude** | |
| Temperature Mid [°C] | 0.8069 | 1.0556 | 0.8994 | 0.7602 |

| | | | | |
| --- | --- | --- | --- | --- |
| NaCl Tolerance Mid [% NaCl] | 0.3819 | 0.401 | 0.2434 | 0.2119 |
| **Genomics** | | | **Genomics** | |
| Genome Size Mid [Mbp] | 0.2367 | 0.4789 | 0.3626 | 0.331 |
| GC Content Mid [mol%] | 0.9872 | 2.7396 | 1.4311 | 0.4831 |
| rRNA16S Copy No. Mid [n] | 0.1153 | 0.1155 | 0.105 | 0.1451 |
| **Cell Phenotype** | | | **Cell Phenotype** | |
| Gram-negative [%] | 0.0313 | 0.0749 | 0.0339 | 0.0439 |
| Gram-positive [%] | 0.0313 | 0.0749 | 0.0339 | 0.0439 |
| Spore Formation [%] | 0.0232 | 0.0252 | 0.01 | 0.02 |
| Motility [%] | 0.0036 | 0.1145 | 0.0184 | 0.0357 |
| Multicellularity [%] | 0.0246 | 0.0257 | 0.024 | 0.0373 |
| **Cell Shape** | | | **Cell Shape** | |
| Coccus-shaped [%] | 0.0078 | 0.017 | 0.0044 | 0.0239 |
| Rod-shaped [%] | 0.015 | 0.0428 | 0.0088 | 0.0361 |
| Filament-shaped [%] | 0.0014 | 0.0012 | 0.0005 | 0.0013 |
| Curved-shaped [%] | 0.0071 | 0.0026 | 0.0005 | 0.0036 |
| Spiral-shaped [%] | 0.0031 | 0.0019 | 0.0014 | 0.0039 |

**Table S9: Model quality of linear mixed-effects models (LMER) for community-weighted mean (CWM) of traits across complete bacterial community, persistent, dynamic and transient subset.** N = number of observations per model; AIC = Akaike Information Criterion; $R^2$ marginal = variance explained by fixed effects only (canopy position, month, sampling year); $R^2$ conditional = variance explained by fixed and random effects combined; Variance tree identity = random intercept variance at tree level; Var_residual = residual variance; Model singularity = model with singular fit (random effect variance at tree level = 0), consider it when interpreting. Table is sorted by trait category.

| Trait | N | AIC | R2_marginal % | R2_conditional % | variance tree identity | Var_residual | model singularity |
| --- | --- | --- | --- | --- | --- | --- | --- |
| **Complete bacterial community** | | | | | | | |
| **Ecological Amplitude** | | | | | | | |
| Temperature Mid [°C] | 520 | 1618.4 | 28.7 | 31.9 | 0.058 | 1.2123 | no |
| NaCl Tolerance Mid [% NaCl] | 520 | 861.2 | 21.6 | 26.2 | 0.0172 | 0.2746 | no |
| **Genomics** | | | | | | | |
| Genome Size Mid [Mbp] | 520 | 813.5 | 29.6 | 32.9 | 0.0124 | 0.2508 | no |
| GC Content Mid [mol%] | 520 | 2557.4 | 24.6 | 28.5 | 0.4165 | 7.6027 | no |
| rRNA16S Copy No. Mid [n] | 520 | 336.8 | 13.5 | 17.3 | 0.0046 | 0.0987 | no |
| **Cell Phenotype** | | | | | | | |
| Gram-negative [%] | 520 | -1001.7 | 23 | 25.1 | 0.0002 | 0.0072 | no |
| Gram-positive [%] | 520 | -1001.7 | 23 | 25.1 | 0.0002 | 0.0072 | no |
| Spore Formation [%] | 520 | -1608.6 | 9.5 | 13.4 | 0.0001 | 0.0022 | no |
| Motility [%] | 520 | -1018.4 | 32.1 | 36.1 | 0.0004 | 0.0069 | no |

| | | | | | | | |
| --- | --- | --- | --- | --- | --- | --- | --- |
| Multicellularity [%] | 520 | -1513.3 | 14.9 | 16.9 | 0.0001 | 0.0027 | no |
| **Cell Shape** | | | | | | | |
| Coccus-shaped [%] | 520 | -1986.9 | 21.4 | 23.9 | 0 | 0.001 | no |
| Rod-shaped [%] | 520 | -1632.5 | 26.9 | 27.5 | 0 | 0.0021 | no |
| Filament-shaped [%] | 520 | -4487.6 | 9.1 | 0 | 0 | 0 | no |
| Curved-shaped [%] | 520 | -3287.4 | 15.8 | 0 | 0 | 0.0001 | no |
| Spiral-shaped [%] | 520 | -3938.7 | 13.3 | 0 | 0 | 0 | no |
| **Persistent** | | | | | | | |
| **Ecologica Amplitude** | | | | | | | |
| Temperature Mid [°C] | 520 | 1474.8 | 32.6 | 35.1 | 0.036 | 0.9171 | no |
| NaCl Tolerance Mid [% NaCl] | 520 | 869.3 | 20.8 | 24.4 | 0.0135 | 0.2798 | no |
| **Genomics** | | | | | | | |
| Genome Size Mid [Mbp] | 520 | 778.6 | 32.2 | 35.3 | 0.0112 | 0.2344 | no |
| GC Content Mid [mol%] | 520 | 2373 | 25 | 29.2 | 0.3149 | 5.2953 | no |
| rRNA16S Copy No. Mid [n] | 520 | 415.9 | 15.3 | 18.8 | 0.0049 | 0.1154 | no |
| **Cell Phenotype** | | | | | | | |
| Gram-negative [%] | 520 | -1019.2 | 23.4 | 25.6 | 0.0002 | 0.007 | no |
| Gram-positive [%] | 520 | -1019.2 | 23.4 | 25.6 | 0.0002 | 0.007 | no |
| Spore Formation [%] | 520 | -1576.7 | 11.5 | 15.1 | 0.0001 | 0.0023 | no |
| Motility [proportion] | 520 | -1014.1 | 33.3 | 38.3 | 0.0006 | 0.007 | no |
| Multicellularity [proportion] | 520 | -1508.7 | 17.1 | 20.2 | 0.0001 | 0.0027 | no |

| | | | | | | | |
|---|---|---|---|---|---|---|---|
| **Cell Shape** | | | | | | | |
| Coccus-shaped [%] | 520 | -2263.8 | 17 | 0 | 0 | 0.0006 | **yes** |
| Rod-shaped [%] | 520 | -1674.1 | 24.3 | 24.8 | 0 | 0.002 | no |
| Filament-shaped [%] | 520 | -4686.6 | 13.8 | 0 | 0 | 0 | no |
| Curved-shaped [%] | 520 | -3266.6 | 17 | 0 | 0 | 0.0001 | no |
| Spiral-shaped [%] | 520 | -3917.9 | 13.8 | 0 | 0 | 0 | no |
| **Dynamic** | | | | | | | |
| **Ecological Amplitude** | | | | | | | |
| Temperature Mid [°C] | 506 | 2221.6 | 7.9 | 10.6 | 0.1353 | 4.4672 | no |
| NaCl Tolerance Mid [% NaCl] | 506 | 1455.1 | 12.6 | 17 | 0.05 | 0.9503 | no |
| **Genomics** | | | | | | | |
| Genome Size Mid [Mbp] | 506 | 1339.6 | 8.4 | 9.6 | 0.0101 | 0.7623 | no |
| GC Content Mid [mol%] | 506 | 3271.7 | 6.6 | 9.3 | 1.0693 | 36.9668 | no |
| rRNA16S Copy No. Mid [n] | 506 | 612.1 | 5.5 | 7.1 | 0.003 | 0.1761 | no |
| **Cell Phenotype** | | | | | | | |
| Gram-negative [%] | 506 | -289.6 | 6 | 8.8 | 0.0009 | 0.0286 | no |
| Gram-positive [%] | 506 | -289.6 | 6 | 8.8 | 0.0009 | 0.0286 | no |
| Spore Formation [%] | 506 | -725.6 | 6.8 | 0 | 0 | 0.0121 | **yes** |
| Motility [proportion] | 506 | -606.4 | 10.9 | 11.2 | 0.0001 | 0.0153 | no |
| Multicellularity [%] | 506 | -758.5 | 9.4 | 0 | 0 | 0.0113 | **yes** |
| Cell Shape | | | | | | | |

| | | | | | | | |
|---|---|---|---|---|---|---|---|
| Coccus-shaped [%] | 506 | -680.1 | 14.2 | 17.3 | 0.0005 | 0.013 | no |
| Rod-shaped [%] | 506 | -575.3 | 12 | 15.5 | 0.0007 | 0.016 | no |
| Filament-shaped [%] | 506 | -3566.3 | 9.6 | 0 | 0 | 0 | no |
| Curved-shaped [%] | 506 | -2453.6 | 6.8 | 0 | 0 | 0.0004 | no |
| Spiral-shaped [%] | 506 | -2939.9 | 9 | 0 | 0 | 0.0001 | **yes** |
| **Transient** | | | | | | | |
| **Ecological Amplitude** | | | | | | | |
| Temperature Mid [°C] | 509 | 2263 | 7.7 | 11.1 | 0.1769 | 4.7179 | no |
| NaCl Tolerance Mid [% NaCl] | 509 | 1296 | 3.7 | 4.8 | 0.0081 | 0.6884 | no |
| **Genomics** | | | | | | | |
| Genome Size Mid [Mbp] | 509 | 1316.3 | 7.8 | 9.7 | 0.0148 | 0.7141 | no |
| GC Content Mid [mol%] | 509 | 3071.1 | 4 | 4.2 | 0.0461 | 24.1161 | no |
| rRNA16S Copy No. Mid [n] | 509 | 892.6 | 2.8 | 0 | 0 | 0.3096 | **yes** |
| **Cell Phenotype** | | | | | | | |
| Gram-negative [%] | 509 | -445.3 | 3.3 | 4.9 | 0.0004 | 0.0211 | no |
| Gram-positive [%] | 509 | -445.3 | 3.3 | 4.9 | 0.0004 | 0.0211 | no |
| Spore Formation [%] | 509 | -723.6 | 1.1 | 0 | 0 | 0.0122 | no |
| Motility [%] | 509 | -531.4 | 2.7 | 0 | 0 | 0.0179 | **yes** |
| Multicellularity [%] | 509 | -922.5 | 5.4 | 0 | 0 | 0.0082 | **yes** |
| **Cell Shape** | | | | | | | |
| Coccus-shaped [%] | 509 | -1087.1 | 2.9 | 4.3 | 0.0001 | 0.0059 | no |

| | | | | | | | |
|---|---|---|---|---|---|---|---|
| Rod-shaped [%] | 509 | -859.8 | 4.2 | 4.7 | 0.0001 | 0.0093 | no |
| Filament-shaped [%] | 509 | -3506 | 1.7 | 0 | 0 | 0 | **yes** |
| Curved-shaped [%] | 509 | -2517.6 | 3.9 | 0 | 0 | 0.0003 | **yes** |
| Spiral-shaped [%] | 509 | -2924.6 | 5.2 | 0 | 0 | 0.0001 | **yes** |

**Table S10: Results of linear mixed-effects models (LMER) for community-weighted mean (CWM) of traits across bacterial community components.** Model were fitted using the modelformular: $trait \sim canopy\ position \times month + sampling\ year + (1 \mid tree\ identity)$. F = F-statistic (Type III ANOVA, Satterthwaite); df = degrees of freedom; p value = significance threshold with $\alpha < 0.05$. Bold p-values indicate significance ($p < 0.05$). Table is sorted by trait category.

| **Traits** | **Canopy Position** | | | **Month** | | | **Interaction Canopy position $x$ Month** | | | **Sampling Year** | | |
|---|---|---|---|---|---|---|---|---|---|---|---|---|
| | **F Value** | **Df** | **p value** | **F Value** | **Df** | **p value** | **F Value** | **Df** | **p value** | **F Value** | **Df** | **p value** |
| **Complete** | | | | | | | | | | | | |
| **Ecological Amplitude** | | | | | | | | | | | | |
| Temperature Mid [°C] | 86.43 | 1 | **< 0.001** | 28.77 | 3 | **< 0.001** | 8.57 | 3 | **< 0.001** | 33.65 | 1 | **< 0.001** |
| NaCl Tolerance Mid [% NaCl] | 67.53 | 1 | **< 0.001** | 18.51 | 3 | **< 0.001** | 10.55 | 3 | **< 0.001** | 6.43 | 1 | **< 0.05** |
| **Genomics** | | | | | | | | | | | | |
| Genome Size Mid [Mbp] | 38.55 | 1 | **< 0.001** | 29.72 | 3 | **< 0.001** | 12.67 | 3 | **< 0.001** | 85.27 | 1 | **< 0.001** |
| GC Content Mid [mol%] | 36.75 | 1 | **< 0.001** | 32.13 | 3 | **< 0.001** | 7.71 | 3 | **< 0.001** | 31.85 | 1 | **< 0.001** |
| rRNA16S Copy No. Mid [n] | 23.01 | 1 | **< 0.001** | 1.25 | 3 | 0.29 | 0.9 | 3 | 0.442 | 56.55 | 1 | **< 0.001** |
| **Cell Phenotype** | | | | | | | | | | | | |
| Gram-negative [%] | 20.9 | 1 | **< 0.001** | 24.81 | 3 | **< 0.001** | 9.66 | 3 | **< 0.001** | 46.9 | 1 | **< 0.001** |
| Gram-positive [%] | 20.9 | 1 | **< 0.001** | 24.81 | 3 | **< 0.001** | 9.66 | 3 | **< 0.001** | 46.9 | 1 | **< 0.001** |
| Spore Formation [%] | 26.94 | 1 | **< 0.001** | 6.86 | 3 | **< 0.001** | 2.48 | 3 | 0.061 | 6.33 | 1 | **< 0.05** |
| Motility [%] | 1.69 | 1 | 0.194 | 49.98 | 3 | **< 0.001** | 9.17 | 3 | **< 0.001** | 95.14 | 1 | **< 0.001** |

| | | | | | | | | | | | | |
|---|---|---|---|---|---|---|---|---|---|---|---|---|
| Multicellularity [%] | 27.5 | 1 | **< 0.001** | 6.13 | 3 | **< 0.001** | 14.56 | 3 | **< 0.001** | 12.12 | 1 | **< 0.001** |
| **Cell Shape** | | | | | | | | | | | | |
| Coccus-shaped [%] | 17.57 | 1 | **< 0.001** | 30.83 | 3 | **< 0.001** | 9.33 | 3 | **< 0.001** | 17.15 | 1 | **< 0.001** |
| Rod-shaped [%] | 17.74 | 1 | **< 0.001** | 38.41 | 3 | **< 0.001** | 11.23 | 3 | **< 0.001** | 38.3 | 1 | **< 0.001** |
| Filament-shaped [%] | 25.23 | 1 | **< 0.001** | 3.73 | 3 | **< 0.05** | 6.28 | 3 | **< 0.001** | 0.51 | 1 | 0.477 |
| Curved-shaped [%] | 58.46 | 1 | **< 0.001** | 1.31 | 3 | 0.27 | 0.86 | 3 | 0.464 | 30.98 | 1 | **< 0.001** |
| Spiral-shaped [%] | 36.84 | 1 | **< 0.001** | 2.19 | 3 | 0.088 | 4.93 | 3 | **< 0.01** | 22.53 | 1 | **< 0.001** |
| **Persistent** | | | | | | | | | | | | |
| **Ecological Amplitude** | | | | | | | | | | | | |
| Temperature Mid [°C] | 91.12 | 1 | **< 0.001** | 33.52 | 3 | **< 0.001** | 11.68 | 3 | **< 0.001** | 50.79 | 1 | **< 0.001** |
| NaCl Tolerance Mid [% NaCl] | 66.9 | 1 | **< 0.001** | 15.71 | 3 | **< 0.001** | 10.38 | 3 | **< 0.001** | 7.55 | 1 | **< 0.01** |
| **Genomics** | | | | | | | | | | | | |
| Genome Size Mid [Mbp] | 30.69 | 1 | **< 0.001** | 28.89 | 3 | **< 0.001** | 15.15 | 3 | **< 0.001** | 119.81 | 1 | **< 0.001** |
| GC Content Mid [mol%] | 23.62 | 1 | **< 0.001** | 35.43 | 3 | **< 0.001** | 6.97 | 3 | **< 0.001** | 41.72 | 1 | **< 0.001** |
| rRNA16S Copy No. Mid [n] | 14.79 | 1 | **< 0.001** | 2.89 | 3 | **< 0.05** | 1.72 | 3 | 0.162 | 71.97 | 1 | **< 0.001** |
| **Cell Phenotype** | | | | | | | | | | | | |
| Gram-negative [%] | 18.03 | 1 | **< 0.001** | 21.5 | 3 | **< 0.001** | 10.24 | 3 | **< 0.001** | 61.65 | 1 | **< 0.001** |
| Gram-positive [%] | 18.03 | 1 | **< 0.001** | 21.5 | 3 | **< 0.001** | 10.24 | 3 | **< 0.001** | 61.65 | 1 | **< 0.001** |
| Spore Formation [%] | 29.56 | 1 | **< 0.001** | 5.37 | 3 | **< 0.01** | 3.74 | 3 | **< 0.05** | 21.06 | 1 | **< 0.001** |
| Motility [%] | 0.24 | 1 | 0.623 | 49.78 | 3 | **< 0.001** | 8.73 | 3 | **< 0.001** | 117.19 | 1 | **< 0.001** |

| | | | | | | | | | | | | |
|---|---|---|---|---|---|---|---|---|---|---|---|---|
| Multicellularity [%] | 28.96 | 1 | **< 0.001** | 6.74 | 3 | **< 0.001** | 18.48 | 3 | **< 0.001** | 17.12 | 1 | **< 0.001** |
| **Cell Shape** | | | | | | | | | | | | |
| Coccus-shaped [%] | 12.45 | 1 | **< 0.001** | 13.36 | 3 | **< 0.001** | 6.52 | 3 | **< 0.001** | 43.88 | 1 | **< 0.001** |
| Rod-shaped [%] | 14.73 | 1 | **< 0.001** | 25.59 | 3 | **< 0.001** | 9 | 3 | **< 0.001** | 61.12 | 1 | **< 0.001** |
| Filament-shaped [%] | 49.28 | 1 | **< 0.001** | 5.24 | 3 | **< 0.01** | 7.05 | 3 | **< 0.001** | 4.82 | 1 | **< 0.05** |
| Curved-shaped [%] | 77.15 | 1 | **< 0.001** | 1.64 | 3 | 0.178 | 1.43 | 3 | 0.234 | 21.19 | 1 | **< 0.001** |
| Spiral-shaped [%] | 50.88 | 1 | **< 0.001** | 3.07 | 3 | **< 0.05** | 5.28 | 3 | **< 0.01** | 9.78 | 1 | **< 0.01** |
| **Dynamic** | | | | | | | | | | | | |
| **Ecological Amplitude** | | | | | | | | | | | | |
| Temperature Mid [°C] | 6.95 | 1 | **< 0.01** | 8.25 | 3 | **< 0.001** | 2.36 | 3 | 0.071 | 5.13 | 1 | **< 0.05** |
| NaCl Tolerance Mid [% NaCl] | 25.27 | 1 | **< 0.001** | 9.65 | 3 | **< 0.001** | 5.55 | 3 | **< 0.001** | 8.91 | 1 | **< 0.01** |
| **Genomics** | | | | | | | | | | | | |
| Genome Size Mid [Mbp] | 13.94 | 1 | **< 0.001** | 6.95 | 3 | **< 0.001** | 2.55 | 3 | 0.055 | 4.37 | 1 | **< 0.05** |
| GC Content Mid [mol%] | 2.12 | 1 | 0.146 | 6.89 | 3 | **< 0.001** | 4.71 | 3 | **< 0.01** | 0.02 | 1 | 0.894 |
| rRNA16S Copy No. Mid [n] | 4.03 | 1 | **< 0.05** | 5.38 | 3 | **< 0.01** | 3.44 | 3 | **< 0.05** | 0.22 | 1 | 0.642 |
| **Cell Phenotype** | | | | | | | | | | | | |
| Gram-negative [%] | 6.51 | 1 | **< 0.05** | 4.3 | 3 | **< 0.01** | 2.12 | 3 | 0.097 | 7.05 | 1 | **< 0.01** |
| Gram-positive [%] | 6.51 | 1 | **< 0.05** | 4.3 | 3 | **< 0.01** | 2.12 | 3 | 0.097 | 7.05 | 1 | **< 0.01** |
| Spore Formation [%] | 12.42 | 1 | **< 0.001** | 4.75 | 3 | **< 0.01** | 1.14 | 3 | 0.331 | 4.67 | 1 | **< 0.05** |
| Motility [%] | 10.4 | 1 | **< 0.01** | 10.96 | 3 | **< 0.001** | 4.68 | 3 | **< 0.01** | 3.93 | 1 | **< 0.05** |

| | | | | | | | | | | | | |
|---|---|---|---|---|---|---|---|---|---|---|---|---|
| Multicellularity [%] | 13.36 | 1 | **< 0.001** | 6.79 | 3 | **< 0.001** | 5.57 | 3 | **< 0.001** | 4.91 | 1 | **< 0.05** |
| **Cell Shape** | | | | | | | | | | | | |
| Coccus-shaped [%] | 5.57 | 1 | **< 0.05** | 20.91 | 3 | **< 0.001** | 2.89 | 3 | **< 0.05** | 5.64 | 1 | **< 0.05** |
| Rod-shaped [%] | 4.55 | 1 | **< 0.05** | 17.3 | 3 | **< 0.001** | 3.22 | 3 | **< 0.05** | 3.67 | 1 | 0.056 |
| Filament-shaped [%] | 22.68 | 1 | **< 0.001** | 6.09 | 3 | **< 0.001** | 2.05 | 3 | 0.106 | 6.63 | 1 | **< 0.05** |
| Curved-shaped [%] | 12.98 | 1 | **< 0.001** | 4.74 | 3 | **< 0.01** | 1.6 | 3 | 0.188 | 4.98 | 1 | **< 0.05** |
| Spiral-shaped [%] | 13.41 | 1 | **< 0.001** | 3.27 | 3 | **< 0.05** | 2.21 | 3 | 0.086 | 21.34 | 1 | **< 0.001** |
| **Transient** | | | | | | | | | | | | |
| **Ecological Amplitude** | | | | | | | | | | | | |
| Temperature Mid [°C] | 21.46 | 1 | **< 0.001** | 3.07 | 3 | **< 0.05** | 2.09 | 3 | 0.1 | 5.17 | 1 | **< 0.05** |
| NaCl Tolerance Mid [% NaCl] | 10.77 | 1 | **< 0.01** | 1.68 | 3 | 0.17 | 1.08 | 3 | 0.356 | 0.91 | 1 | 0.34 |
| **Genomics** | | | | | | | | | | | | |
| Genome Size Mid [Mbp] | 23.04 | 1 | **< 0.001** | 3.96 | 3 | **< 0.01** | 2.09 | 3 | 0.101 | 1.69 | 1 | 0.195 |
| GC Content Mid [mol%] | 10.63 | 1 | **< 0.01** | 0.25 | 3 | 0.861 | 0.97 | 3 | 0.404 | 6.22 | 1 | **< 0.05** |
| rRNA16S Copy No. Mid [n] | 4.45 | 1 | **< 0.05** | 1.67 | 3 | 0.174 | 0.57 | 3 | 0.636 | 3.88 | 1 | **< 0.05** |
| **Cell Phenotype** | | | | | | | | | | | | |
| Gram-negative [%] | 6.8 | 1 | **< 0.01** | 2.71 | 3 | **< 0.05** | 0.62 | 3 | 0.604 | 0.41 | 1 | 0.521 |
| Gram-positive [%] | 6.8 | 1 | **< 0.01** | 2.71 | 3 | **< 0.05** | 0.62 | 3 | 0.604 | 0.41 | 1 | 0.521 |
| Spore Formation [%] | 1.03 | 1 | 0.311 | 0.99 | 3 | 0.395 | 0.41 | 3 | 0.743 | 0.06 | 1 | 0.8 |
| Motility [%] | 2.37 | 1 | 0.124 | 1.54 | 3 | 0.203 | 1.68 | 3 | 0.17 | 1.78 | 1 | 0.183 |

| | | | | | | | | | | | | |
|---|---|---|---|---|---|---|---|---|---|---|---|---|
| Multicellularity [%] | 8.77 | 1 | **< 0.01** | 4.02 | 3 | **< 0.01** | 1.3 | 3 | 0.273 | 4.05 | 1 | **< 0.05** |
| **Cell Shape** | | | | | | | | | | | | |
| Coccus-shaped [%] | 0.41 | 1 | 0.521 | 2.83 | 3 | **< 0.05** | 1.54 | 3 | 0.204 | 1.47 | 1 | 0.226 |
| Rod-shaped [%] | 1.04 | 1 | 0.309 | 3.4 | 3 | **< 0.05** | 2.03 | 3 | 0.109 | 4.23 | 1 | **< 0.05** |
| Filament-shaped [%] | 0.66 | 1 | 0.416 | 0.89 | 3 | 0.446 | 1.78 | 3 | 0.15 | 0.46 | 1 | 0.498 |
| Curved-shaped [%] | 0.09 | 1 | 0.761 | 0.94 | 3 | 0.419 | 0.32 | 3 | 0.809 | 16.77 | 1 | **< 0.001** |
| Spiral-shaped [%] | 1.53 | 1 | 0.217 | 2.22 | 3 | 0.085 | 0.43 | 3 | 0.73 | 19.68 | 1 | **< 0.001** |

**Table S11: Coverage of community components compared to the complete dataset and the trait-annotated subsets.** a) Read and genus coverage of the persistent, dynamic, and transient subcommunities relative to the complete bacterial community. B) The corresponding coverage after subsetting each subcommunity to genera with available trait information in BactoTraits 2026 relative to the complete dataset. C) Trait-annotated subsets coverage relative to each respective subcommunity.

| **a) Main Datasets** | | | | |
|---|---|---|---|---|
| **Dataset** | **number of reads** | **proportion of reads [%]** | **number of Genera** | **proportion of Genera [%]** |
| Complete | 45251635 | 100 | 466 | 100 |
| Persistent | 34930836 | 77.19 | 55 | 11.8 |
| Dynamic | 7266720 | 16.06 | 87 | 18.67 |
| Transient | 3054079 | 6.75 | 441 | 94.64 |
| **b) Coverage of trait annotated subsets versus main complete Dataset** | | | | |
| Complete | 21222370 | 46.9 | 425 | 91.2 |
| Persistent | 18871466 | 41.7 | 50 | 10.73 |
| Dynamic | 1217094 | 2.69 | 75 | 16.09 |
| Transient | 1133810 | 2.51 | 402 | 86.27 |
| **c) Coverage of trait annotated subsets versus respective main datasets** | | | | |
| Complete | 21222370 | 46.9 | 425 | 91.2 |
| Persistent | 18871466 | 54.03 | 50 | 90.91 |
| Dynamic | 1217094 | 16.75 | 75 | 86.21 |
| Transient | 1133810 | 37.12 | 402 | 91.16 |

**Table S12: Results of the Procrustes analysis, which examined the similarity between the full genus-level datasets and the trait-annotated genus-level subsets.** Ordinations were based on css normalized, genus aggregated abundance tables. Procrustes correlation coefficient and significance were calculated using the protest function (vegan) with 999 permutations. N indicates the number of samples included in the analysis after removing empty samples. A high correlation coefficient indicates that the trait-annotaited subset retains the overall community structure.

| Dataset | N | Correlation coefficient | Significance (p-value) |
| --- | --- | --- | --- |
| Complete | 520 | 0.9975 | 0.001 |
| Persistent | 520 | 0.9975 | 0.001 |
| Dynamic | 506 | 0.9023 | 0.001 |
| Transient | 509 | 0.4918 | 0.001 |

**Table S13: Results of Permutational ANOVA on models of partial distance-based redundancy analysis (dbRDA) on Genus level.** Significance of constrained ordination models was assessed using permutational anova with 9999 permutations separately for dbRDA model using canopy position and month as constraining variables, with tree identity and sampling year as conditioning variables. Results are shown for the complete bacterial community and its persistent, dynamic, and transient subset on genus level.

| Level | Dataset | Factor | Df | F_value | p_value |
| --- | --- | --- | --- | --- | --- |
| Genus | Complete | Canopy Position | 1 | 21.747 | 0.0001 |
| Genus | Complete | Month | 3 | 8.174 | 0.0001 |
| Genus | Persistent | Canopy Position | 1 | 22.536 | 0.0001 |
| Genus | Persistent | Month | 3 | 8.669 | 0.0001 |
| Genus | Dynamic | Canopy Position | 1 | 7.599 | 0.0001 |
| Genus | Dynamic | Month | 3 | 5.871 | 0.0001 |
| Genus | Transient | Canopy Position | 1 | 6.931 | 0.0001 |
| Genus | Transient | Month | 3 | 1.676 | 0.0001 |

**Table S14 Partial PERMANOVA results for bacterial community composition across community subsets.** Variation in bacterial community composition (Bray-Curtis dissimilarity on CSS-normalized genus-level read counts) was partitioned using PERMANOVA (adonis2, by = "margin", 9999 permutations) with canopy position, month, tree identity, and sampling year as predictors. Partial $R^2$ represents the proportion of variation explained by each factor adjusted for all other factors. All factors were tested simultaneously in a single model. $R^2$ = partial effect size; $R^2$% = partial effect size in percent; F = F-statistic; p = permutation p-value. Analyses were performed separately for the complete bacterial community and the persistent, dynamic, and transient subsets.

| Dataset | Factor | R2 | R2_pct | F_value | p_value |
| --- | --- | --- | --- | --- | --- |
| Complete | exposition | 0.0436 | 4.36 | 26.744 | 0.0001 |
| Complete | month | 0.0486 | 4.86 | 9.933 | 0.0001 |
| Complete | treeid | 0.0317 | 3.17 | 2.775 | 0.0001 |
| Complete | samplingyear | 0.0498 | 4.98 | 30.555 | 0.0001 |
| Persistent | exposition | 0.0464 | 4.64 | 29.033 | 0.0001 |
| Persistent | month | 0.0528 | 5.28 | 10.995 | 0.0001 |
| Persistent | treeid | 0.0324 | 3.24 | 2.895 | 0.0001 |
| Persistent | samplingyear | 0.0584 | 5.84 | 36.522 | 0.0001 |
| Dynamic | exposition | 0.0168 | 1.68 | 9.245 | 0.0001 |
| Dynamic | month | 0.0387 | 3.87 | 7.103 | 0.0001 |
| Dynamic | treeid | 0.028 | 2.8 | 2.205 | 0.0001 |
| Dynamic | samplingyear | 0.0103 | 1.03 | 5.653 | 0.0001 |
| Transient | exposition | 0.0145 | 1.45 | 7.617 | 0.0001 |
| Transient | month | 0.0101 | 1.01 | 1.772 | 0.0001 |
| Transient | treeid | 0.0202 | 2.02 | 1.516 | 0.0001 |
| Transient | samplingyear | 0.0094 | 0.94 | 4.93 | 0.0001 |

**Table S15: Interaction effect between canopy position and sampling month**. Results shown for PERMANOVA (9999 permutations) testing the interaction term for all subsets of the complete bacterial community: persistent, dynamic and transient.

| Dataset | Effect | SumOfSquares | DF | F_value | p_value |
|---|---|---|---|---|---|
| Persistent | Canopy position $x$ Month | 1.372341 | 3 | 2.402509 | 0.0003 |
| Dynamic | Canopy position $x$ Month | 1.98434 | 3 | 1.770234 | 0.0001 |
| Transient | Canopy position $x$ Month | 1.509753 | 3 | 1.231676 | 0.0243 |

**Table S16: Monthly canopy position effects on bacterial community composition at genus level for each subset of complete bacterial community: Persistent, dynamic and transient.** PERMANOVA results (9999 permutations, by = "margin") to test the independent effect of canopy position per month, with tree identity and sampling year included as covariates. Hierarchal bootstrap results showing $R^2$ estimates (tree-blocked resampling, n = 9999) of the canopy position effect and 95% confidence intervals.

| Identity | | PERMANOVA | | | Hierarichal bootstraping | | |
|---|---|---|---|---|---|---|---|
| **Subset** | **Factor: Month** | **R2 [%]** | **F_value** | **p_value** | **Median R2 [%]** | **CI_lower** | **CI_upper** |
| Persistent | June | 6.8 | 10.698 | 0.0001 | 6.9966 | 3.6813 | 12.4938 |
| Persistent | July | 7.53 | 10.205 | 0.0001 | 7.789 | 4.1445 | 13.4319 |
| Persistent | August | 4.71 | 8.477 | 0.0001 | 5.0427 | 3.7506 | 7.4674 |
| Persistent | September | 5.44 | 9.697 | 0.0001 | 5.2614 | 3.408 | 9.5503 |
| Dynamic | June | 2.77 | 3.716 | 0.0001 | 3.2972 | 2.2188 | 5.6345 |
| Dynamic | July | 2.53 | 2.883 | 0.0001 | 3.1683 | 2.2362 | 5.5462 |
| Dynamic | August | 2.97 | 4.524 | 0.0001 | 3.3276 | 2.379 | 5.979 |
| Dynamic | September | 2.69 | 3.927 | 0.0001 | 3.0937 | 1.8094 | 5.9481 |
| Transient | June | 2.11 | 2.624 | 0.0001 | 2.7309 | 2.0274 | 4.1138 |
| Transient | July | 1.94 | 2.128 | 0.0005 | 2.6372 | 1.9434 | 4.5208 |
| Transient | August | 2.01 | 2.967 | 0.0001 | 2.5903 | 1.7075 | 4.3312 |
| Transient | September | 2.55 | 3.731 | 0.0001 | 3.0143 | 2.085 | 4.6466 |
